# Motor cortex shapes sensorimotor and cognitive signals in a primary somatosensory nucleus

**DOI:** 10.64898/2026.12.05.771614

**Authors:** Yongjie Gao, Ann Greenwood, Brian Kardon, Luke Kotsides, Jesse H. Goldberg

## Abstract

Touch-guided behavior requires integrating tactile signals with body state and task demands^1–5^. This integration is thought to occur in the cortex, yet what primary sensory nuclei represent during behavior, and the role of cortical feedback, remain poorly understood^6–8^. Here we recorded from the mouse brainstem trigeminal nucleus (TN), the first central stage of tongue touch, while mice used touch to re-aim their licks toward a displaced water spout^9^. TN neurons encoded the site of spout contact on the tongue, tongue position and lick phase. Unexpectedly, they also encoded cognitive signals not explained by ongoing sensory or motor events, including the position of a lick within a sequence and a memory of spout location that lasted seconds. Touch was almost never represented alone: single neurons mixed sensorimotor and cognitive signals in diverse combinations. We then recorded TN neurons during optogenetic inactivation of cortex. Inactivating motor, but not somatosensory, cortex reduced the encoding of touch and tongue position, the two signals needed for re-aiming. It also impaired the memory of spout location and reorganized the coding of lick sequence. Thus, the first central stage of touch processing carries a mixture of sensory, motor and cognitive signals usually assigned to cortex, and motor cortex both enhances its task-relevant sensory representations and shapes its cognitive signals.

## Main

When your fingers sense a phone slipping from your grasp, you may catch it with your other hand, but not if that hand holds a cup of hot tea. Acting on touch requires combining tactile feedback with sensorimotor signals about the posture and movement of the body^1,2^, as well as with cognitive signals not derived from the senses at that moment, such as knowledge that hot tea spills and burns^3–5^.

Where in the sensorimotor hierarchy are these signals combined? In classic views, primary somatosensory nuclei relay tactile and proprioceptive signals through the thalamus to cortex^6–8^, where afferent signals are thought to be integrated with body state and cognitive variables such as task context, motor sequence information and memory^10,11^. While recent recordings show that afferent streams of touch and effector position and complex tactile features can be integrated in primary central sensory nuclei^12–16^, these nuclei have rarely been recorded in behaving animals and the full range of task-related representations remains unclear^17–21^. Cortex projects to primary sensory nuclei throughout the brainstem and spinal cord^22–24^, but the role of this top-down feedback beyond gain adjustment of afferent transmission remains unclear^25–28^.

Here we recorded single neurons in the brainstem trigeminal nucleus (TN), the first central nucleus for tongue touch^9,29–31^, while tracking tongue kinematics in 3D as mice used touch to re-aim their licks to a displaced water spout. We then tested how TN signals depend on cortex by optogenetically inactivating tongue–jaw motor (TJM1) or somatosensory (TJS1) cortex during recording. Single TN neurons mixed touch with motor and cognitive signals, and TJM1, but not TJS1, inactivation disrupted both.

### A touch-guided re-aiming task that requires TN activity

We trained head-fixed mice in a touch-guided lick re-aiming task^9^ (Fig. 1a–c; Extended Data Fig. 1a). Mice withheld licking for 1 s to receive an audiovisual cue, then contacted a water spout aligned to the facial midline within 1.3 s to earn a water reward. After the first lick (L1) contact offset, the spout moved left or right or stayed at center, so that the second lick (L2), still aimed centrally, contacted the spout on the left, right or center portion of the tongue surface (Fig. 1a, c). We imaged the tongue in two planes at 1,000 frames per second and segmented it with convolutional neural networks, tracking 3D tongue kinematics at millisecond resolution and localizing the site of spout contact on the tongue surface^9,32^ (Fig. 1b). Consistent with our previous findings, mice used L2 contact to re-aim the third lick (L3) toward the new spout location^9^ (Fig. 1c).

**Figure 1.**
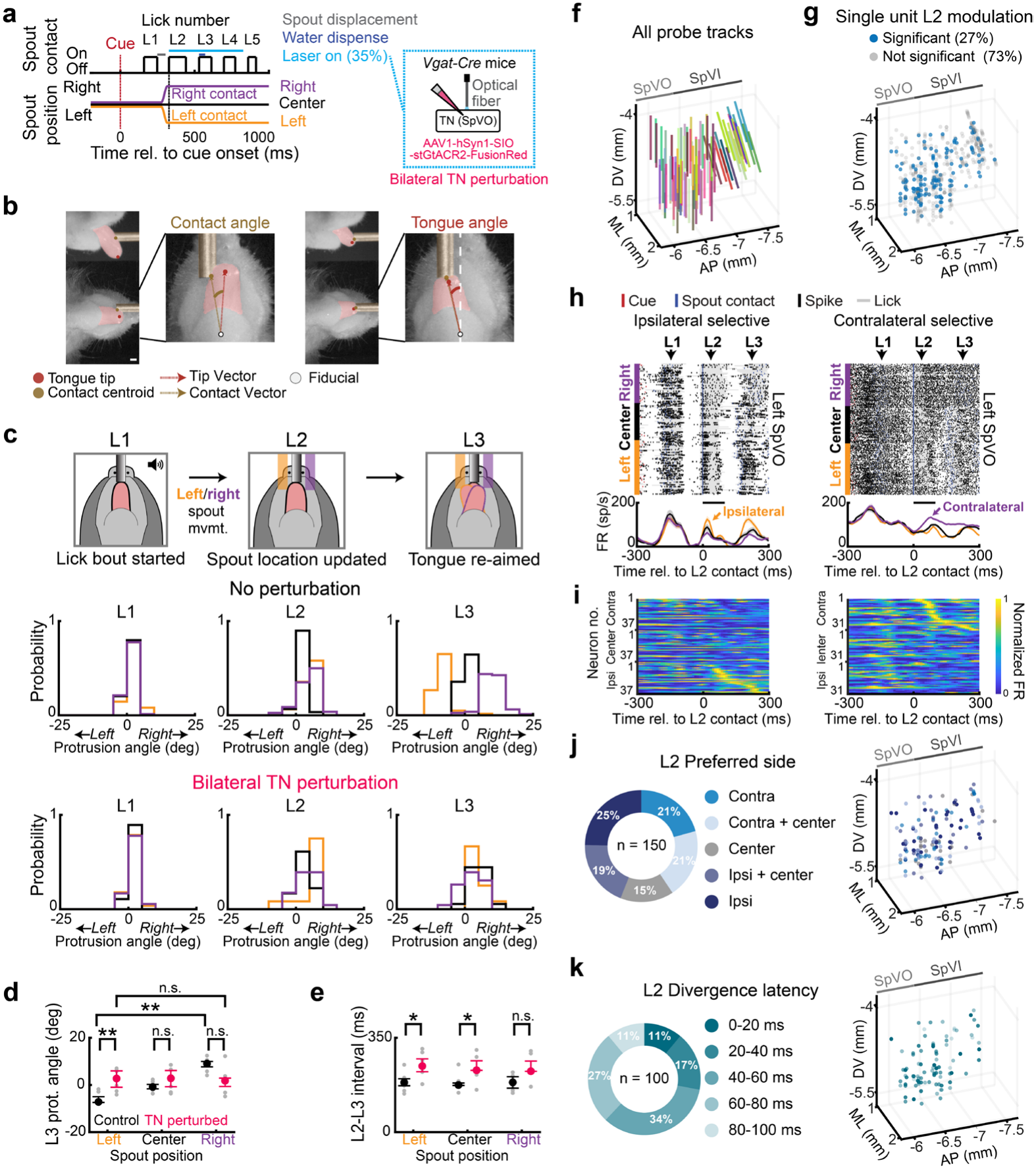
Trigeminal nucleus (TN) is important for touch-guided tongue re-aiming. **a,** Task. After the first lick (L1), the spout was displaced so that the second lick (L2) contacted the spout on the left (orange), the center (black), or the right (purple) side of the tongue. The third lick (L3) re-aimed and triggered water (dark blue). Top right, L2 contact randomly (35%) triggered bilateral optogenetic perturbation of the spinal trigeminal nucleus pars oralis (SpVO). **b,** Tongue segmentation and definitions of contact angle and tongue angle (Methods). Scale bar, 1 mm. **c,** L1–L3 protrusion angles in an example session without (middle) and with (right) TN perturbation. **d, e,** L3 protrusion (prot.) angle (**d**) and L2–L3 intervals (**e**) in control (black) and TN-perturbed (pink) trials (n = 6 mice). Top brackets (**d**), left vs right trials, control and TN perturbation. Median ± IQR. Gray dots, individual mice. Two-sided bootstrap tests, Bonferroni corrected. *P < 0.05; **P < 0.01; n.s., not significant. **f,** Probe tracks (51 sessions, 2 shanks each). SpVI, spinal trigeminal nucleus pars interpolaris. AP, anteroposterior; ML, mediolateral; DV, dorsoventral. **g,** Spatial distribution of single TN neurons with (n = 150) and without (n = 401) significant contact selectivity on L2 (one-way ANOVA across trial types). **h,** Example neurons selective for L2 ipsilateral and contralateral contacts (relative to recording side). Rasters grouped by trial type and secondarily sorted by L2 contact site. Shading, bootstrapped s.e.m. Black line, 100 ms window for L2 selectivity. FR, firing rate. **i,** Min–max normalized mean firing rate of ipsilateral-(left) and contralateral-(right) selective neurons, sorted by peak time. **j,** Percentage (left) and spatial distributions (right) of single neurons selective for ipsilateral (dark blue, n = 37), ipsilateral and center (blue, n = 29), center (gray, n = 23), contralateral and center (light blue, n = 30), and contralateral (cyan, n = 31) contacts (Tukey’s post hoc). **k,** Percentage (left) and spatial distribution (right) of neurons by post-L2-contact divergence latency (20 ms bins, n = 11, 17, 34, 27, 11). Spatial plots map both hemispheres to the same side. Exact statistics (**d**, **e**) in Supplementary Table 1.

To test whether TN activity is needed for re-aiming at the moment touch localizes the displaced spout, we perturbed TN on a subset of trials. We targeted the spinal trigeminal nucleus pars oralis (SpVO), which receives tongue afferents and projects to orofacial motor neurons and to the lateral superior colliculus (latSC) important for touch-guided lick re-aiming^9,33–37^, and photoinactivated inhibitory neurons for 500 ms from L2 contact onset on 35% of trials (Fig. 1a; Extended Data Fig. 1b; Methods). Light altered the firing of half of the recorded TN neurons, suppressing 62 and exciting 17 of 149 (Extended Data Fig. 2d–f). On no-light trials, mice re-aimed L3 toward the displaced spout (left versus right protrusion angle, P < 0.005) and kept later licks aimed there for the rest of the bout (L4 and L5, P < 0.001; Fig. 1c,d; Supplementary Table 1)^9^. On light-on trials, mice still produced L3, but it was no longer re-aimed: protrusion angles on left and right trials did not differ (Fig. 1c,d; Supplementary Table 1; Supplementary Video), L3 was delayed (Fig. 1e), and it missed the spout more often (Extended Data Fig. 1d). Thus, normal TN activity is required for touch-guided re-aiming.

### TN neurons encode touch, tongue position and an audiovisual cue

To survey TN activity during touch-guided re-aiming, we recorded 606 neurons in 51 sessions from 5 mice (Fig. 1f; Methods). Recordings spanned about 1.8 mm of the anteroposterior axis, covering SpVO, the spinal trigeminal nucleus pars interpolaris (SpVI) and sites dorsomedial to the canonical nucleus^29^ (Fig. 1f; Methods).

We first asked if TN neurons encode the two sensorimotor variables that re-aiming requires: where the spout touched the tongue on L2, and where the tongue was aimed on L3. L2 contact site modulated 27% of neurons (150/551 neurons with ≥ 8 trials per trial type reaching L3; Methods; one-way ANOVA; Fig. 1g), with similar fractions preferring ipsilateral (44%, 66) and contralateral (41%, 61) contacts (total n = 150 neurons with significant L2 modulation; Methods; Fig. 1h–j). Responses were fast: 11% (11) of these neurons discriminated between contact sites within 20 ms and 28% (28) within 40 ms (total n = 100 neurons with a significant divergence onset under 100 ms; Methods; Fig. 1k). They were also precise: 27% carried significant information about the L2 contact angle on the tongue surface relative to the midline^9^ (146/546 neurons with ≥ 4 bins containing ≥ 3 trials; Methods; Fig. 2a). L2 contact modulation was present throughout the anteroposterior axis with a higher prevalence in SpVO than SpVI (Fig. 1g,j,k; Extended Data Fig. 3a–c; Supplementary Table 3). Thus, tongue touch is represented rapidly and broadly across TN.

**Figure 2.**
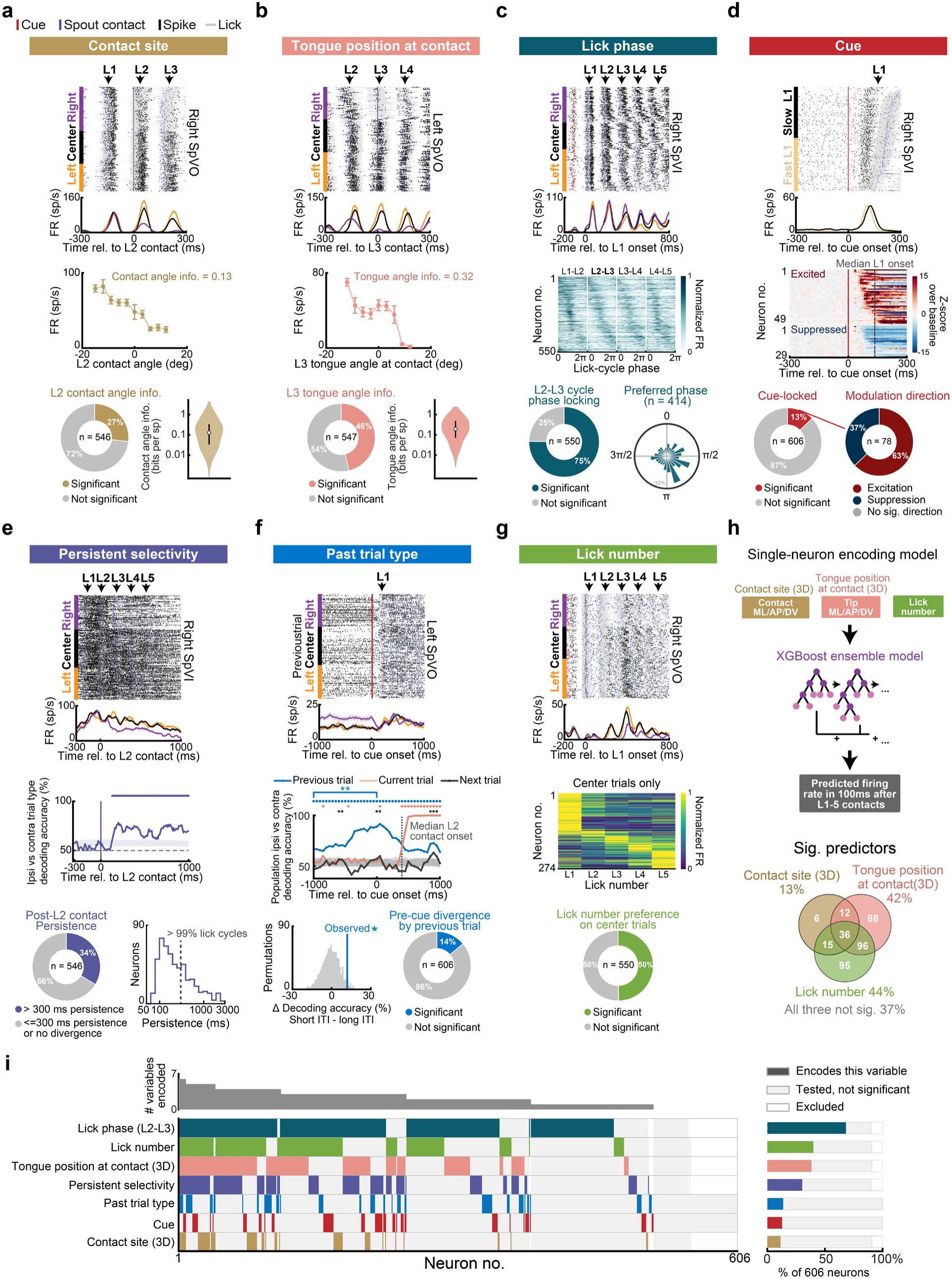
Single trigeminal nucleus (TN) neurons mix various sensorimotor and cognitive signals. **a–g,** Top, example neurons. Rasters are grouped by trial type (left, orange; center, black; right, purple) unless stated. Shading, bootstrapped s.e.m. FR, firing rate. **a,** Raster sorted by second-lick (L2) contact angle. Middle, firing rate versus L2 contact angle. Bottom, percentage (left) and scores (right) of neurons with significant L2 contact info (contact info; brown, median 0.1285, IQR [0.0340, 0.3287]). **b,** Same as **a** but for third-lick (L3) tongue angle (pink, 0.1917, [0.0722, 0.4806]). For **a**, **b**, one-sided permutation tests. **c,** Middle, normalized firing rate across lick cycles (even trials), sorted by L2–L3 cycle phase preference (odd trials). Bottom, percentage (left) and preferred phase (right) of L2-L3 phase-locked neurons. **d,** Raster grouped by first-lick (L1) latency (median split; gold, fast; black, slow). Bottom, percentage of cue-locked neurons (Extended Data Fig. 4) and firing rate of cue-excited (n = 49) and cue-suppressed (n = 29) neurons, sorted by response latency. **e,** Middle, accuracy (AUC) of decoding ipsilateral (ipsi) versus contralateral (contra) spout location from the example neuron. Bottom, percentage (left) and persistence (right) of neurons with post-L2-contact persistence (longest continuous run of significant decoding) > 300 ms (n = 184; log scale; dotted line, 300 ms). **f,** Raster grouped by previous trial type. Middle, population decoding (support vector machine) of spout position in the previous (blue), current (peach) and next (black) trial. Dots, windows significant against the permuted null (shading). Dotted line, median L2 contact onset. Blue bracket, 1 s pre-cue window (one-sided permutation test, P = 0.0010). Bottom left, decoding accuracy was higher (+12%, 95% CI [+0.20, +22.91]) after short (first quartile) than long (fourth) intertrial intervals. One-sided permutation test. P = 0.0410. Bottom right, percentage of neurons with significant pre-cue previous-trial selectivity (n = 84, one-way ANOVA, Tukey’s post hoc). **g,** Bottom, percentage of neurons with lick-number selectivity in center trials (one-way ANOVA) and their normalized FR across lick numbers (even trials), sorted by preferred lick number (odd trials). **h,** XGBoost ensemble model predicting FR in the 100 ms after each L1–L5 contact from contact (brown), tongue position (pink) and lick number (green). Bottom, number of neurons with each family as a significant predictor (one-sided permutation tests; Methods). **i,** Variables encoded by every TN neuron (n = 606 neurons), defined by encoding models (contact, tongue position, lick number; **h**) or by **c–f**. Neurons sorted by number of variables encoded (top); variables sorted by prevalence (right). *P < 0.05; **P < 0.01.

We next examined L3, when the tongue re-aims toward the new spout location. Here, 46% of neurons carried significant information about L3 tongue position, defined as the angle of the tongue tip from the facial midline at the moment of contact (253/547 neurons with ≥ 4 bins containing ≥ 3 trials; Methods; Fig. 2b). Across the L2–L3 lick cycle, 75% of neurons were locked to lick phase, and their preferred phases tiled the cycle (414/550 neurons with ≥ 8 trials per trial type reaching L5; Methods; Fig. 2c). Thus, most TN neurons carry signals related to tongue movement as well as touch.

TN neurons also responded to the audiovisual go cue, a signal that cannot reach TN through its afferents. To separate cue responses from activity related to lick initiation, we used natural trial-to-trial variation in L1 latency to test if each neuron was better aligned to cue or to L1 onset (Extended Data Fig. 4a–d). Thirteen percent (78) of all neurons were cue-locked: 63% (49/78) were excited by the cue, often phasically, and 37% (29/78) were suppressed (total n = all 606 single neurons recorded; Fig. 2d; Extended Data Fig. 4a,e). The latency of cue response was consistent with polysynaptic auditory and visual pathways converging onto TN (median 57.5 ms, IQR [35, 75]; Extended Data Fig. 4f).

### TN neurons encode cognitive signals unattributable to ongoing sensorimotor events

We define cognitive signals as those representing abstract variables, such as trial history, short-term memory, and task structure, that are not explained by ongoing sensorimotor events^38^. The first such variable in our task is spout location. Because the spout is unseen and the whiskers are trimmed (Methods), its location may be held in memory across lick cycles, including intervals when the tongue is inside the mouth and receives no input from the spout. After L2 contact reveals the spout’s location, mice re-aim L3 as well as the subsequent licks in the bout^9^ (Fig. 1c,d). A persistent signal that stores spout position in allocentric space would be useful for implementing this sustained re-aiming.

After L2 contact, the activity of many TN neurons diverged by spout location and stayed divergent across multiple lick cycles (Fig. 2e). In 34% of neurons (184/546 neurons with ≥ 8 trials per trial type reaching L5; non-recentering trials only, see Methods), spout location was decodable for more than 300 ms, longer than 99% of interlick intervals, including periods when the tongue was inside the mouth. Surprisingly, population trajectories for left and right trials remained separated for multiple seconds, extending well beyond the end of trials (Extended Data Fig. 5a). Together these representations suggest that an enduring memory of where the spout was moved is encoded in TN activity.

Motor cortical activity in head-fixed mice is known to represent memory of spout locations and trial outcomes for seconds^39–41^. To test if TN activity also sustained a memory of spout location spanning intertrial intervals when mice were required to withhold licking (Methods), we tested if a linear decoder could recover the previous trial’s spout location from TN population activity (Fig. 2f; Extended Data Fig. 5b; Methods). TN population trajectories remained separated by previous trial type (Extended Data Fig. 5c), and the signal was specific to the preceding trial. Current-trial spout location became decodable only after L2 contact, and next-trial location was never decodable, ruling out anticipation or bias (Fig. 2f; Extended Data Fig. 5b,d). Interestingly, the previous-trial spout position signal weakened with longer intertrial intervals, consistent with a time-dependent memory decay^32^ (Fig. 2f). Although 14% of single neurons were modulated by previous trial type before the cue (84/606 single neurons recorded; Fig. 2f), together they supported significant population decoding. Thus, TN holds a memory of spout location that spans licks and trials.

A second cognitive signal in our task is position in the lick sequence. To isolate it from task events, we analyzed center trials, in which the spout never moved and every lick contacted the same spout location. Even so, 50% of neurons preferred specific lick numbers, and their preferences tiled the bout (274/550 neurons with ≥ 8 trials per trial type reaching L5; Methods; Fig. 2g). To rule out the possibility that lick number stood in for subtle lick-to-lick differences in contact or movement, we fitted single-neuron encoding models to firing in the 100 ms after each L1–L5 contact. The models used four predictor groups: 3D contact site, 3D tongue position, other lick kinematics and lick number (Fig. 2h; Methods). Gradient-boosted tree models (XGBoost)^42–44^, which capture nonlinear effects and interactions, predicted the activity of many neurons (median 17.65% improvement over null, IQR 8.32–28.58%; Extended Data Fig. 6b). Removing lick number significantly reduced performance in 44% of neurons (242/550; Fig. 2h). Poisson GLMs, which capture only linear effects, gave the same result (328/550 neurons; Extended Data Fig. 6).

Two task events could contribute to lick-number preferences. Preferences were not uniform across the bout: half of lick-number neurons preferred L1 and 23% preferred L5, the last lick analyzed, with the rest spread across L2 (7%), L3 (10%) and L4 (10%; n = 274; Fig. 2g). L1 follows the cue, so preferences for L1 could include cue responses. Water was dispensed at L3 contact and could shape the coding of later licks. Neither explains the full pattern. Cue responses cannot account for preferences among L2 to L5, water cannot account for preferences for L1 or L2, and we observed no excess of preferences for L3 or L4, the first licks to contact water. Thus, TN neurons encode a lick’s ordinal position in the bout beyond what ongoing sensorimotor variables explain.

### Single TN neurons mix sensorimotor and cognitive signals

How are these signals distributed across single neurons? Classic labeled-line views of sensory hierarchy predict that each neuron in a primary sensory nucleus represents a single modality. But recent studies show that neurons in primary sensory nuclei mix distinct afferent signals, such as touch and effector position^12–14,16,20^. Mixing of sensory inputs with cognitive task variables, by contrast, has been associated with frontal cortical areas important for decision making^45,46^, not with primary sensory areas.

We used single-neuron tests and encoding models to ask how individual TN neurons combined seven signals: contact site, tongue position, lick phase, lick number, cue, past trial type and memory of spout location (Fig. 2c–i; Methods). Of 606 neurons, 515 encoded at least one signal. Of these, 382 (74%) encoded two or more and 247 (48%) encoded three or more. Mixing did not fall into stereotyped classes: the 382 multi-signal neurons expressed 66 distinct combinations, and the most common accounted for only 11%. Mixing also crossed the sensorimotor–cognitive divide, with 326 neurons combining at least one sensorimotor and one cognitive signal. Excluding lick phase, the most prevalent signal, 46% of neurons (280 of 606) still encoded two or more signals. Single-signal neurons were uncommon (133 of 515), and most of them (90) were locked to lick phase alone. Finally, tactile signals were preferentially combined with lick number (51 neurons versus 30.3 expected), tongue position (48 versus 29.1) and lick phase (63 versus 52.0; all Bonferroni-corrected P ≤ 0.05; Supplementary Table 2; Methods). Although TN subregions differ in cell types and local anatomy, every signal was found across the anteroposterior extent of our recordings at mostly uniform prevalence, with lick number more common in SpVO than in SpVI (Extended Data Fig. 3d–l; Supplementary Table 3).

We interrogated the idea that TN neurons rarely encode touch alone by examining a precise moment of the task when touch needs to be integrated with tongue position. In a recentering variant of the task, the spout returned to center after L3 contact on 35% of trials^9^ (Extended Data Fig. 7a–c; Supplementary Tables 4, 5). On these trials, L4 was aimed at the remembered lateral spout position but received a medial contact, and mice re-aimed L5 to center (Extended Data Fig. 7c; Supplementary Table 4). Contact site alone does not specify this correction. A contact on the right side of the tongue indicates that the spout has returned to center only if the tongue was aimed left. Locating the spout, and re-aiming the next lick, therefore requires integrating contact site with tongue position^9^. Because the two can be dissociated on these trials, L4 contact also offers the cleanest separation of the two signals.

In the latSC, which receives input from TN and is required for touch-guided re-aiming^9,37^, 30% of neurons encoded contact site at L4 on recentering trials. About half of these did so independently of tongue position (35 of 249 neurons, 14%), and the rest also encoded tongue position (41 neurons, 16%; reanalysis of data from Ito et al. 2025^9^; Extended Data Fig. 7d; Methods). We previously hypothesized that the latSC implements the coordinate transformation that combines tongue position with contact in a tongue-based reference frame to compute spout location in a head-based reference frame^9^. This idea predicts that TN encodes touch primarily in a tongue-based reference frame, without regard to tongue position.

Contrary to this prediction, pure contact representations were not common in TN. Of 347 TN neurons analyzed with the same criteria, 47 (14%) encoded contact site and 128 (37%) encoded tongue position (Extended Data Fig. 7e–h). Only 25 (7%) encoded contact site independently of tongue position, compared with 14% in the latSC (P = 0.008, Fisher’s exact test). Nearly half of TN contact neurons (22 of 47) also encoded tongue position, so the integration attributed to the latSC is already under way in TN. All 25 TN neurons that were contact-only at L4 encoded other signals elsewhere in the task (Fig. 2i). More broadly, neurons that encoded contact site or tongue position at L4 also encoded other task variables at other moments, most often lick phase and lick number (84 of 153, 55%, were modulated by lick number; Extended Data Fig. 7f,g,i). Thus, pure contact signals were already rare at the first central stage of tactile processing.

### TJM1 inactivation disrupts both sensorimotor and cognitive signals in TN

Cortex projects to primary sensory nuclei of the spinal cord and brainstem, including TN^22–24,28^. Retrograde tracing from SpVO labeled neurons in both tongue–jaw primary motor cortex (TJM1) and tongue–jaw primary somatosensory cortex (TJS1)^11,47^ (Extended Data Fig. 8a; n = 2 mice), consistent with previous anatomical work^23^. To test how these inputs shape primary sensory representations, we recorded TN neurons while bilaterally photoinactivating TJM1 (n = 3 mice, n = 18 sessions, 138 neurons) or TJS1 (n = 2 mice, n = 13 sessions, 88 neurons) in Vgat-ChR2-eYFP mice^9^. Photoinactivation began at L1 contact and lasted 1 s (Fig. 3a). Recordings spanned SpVO and extended into the posterior principal sensory nucleus (PrV) and anterior SpVI of TN (Extended Data Fig. 8f).

**Figure 3.**
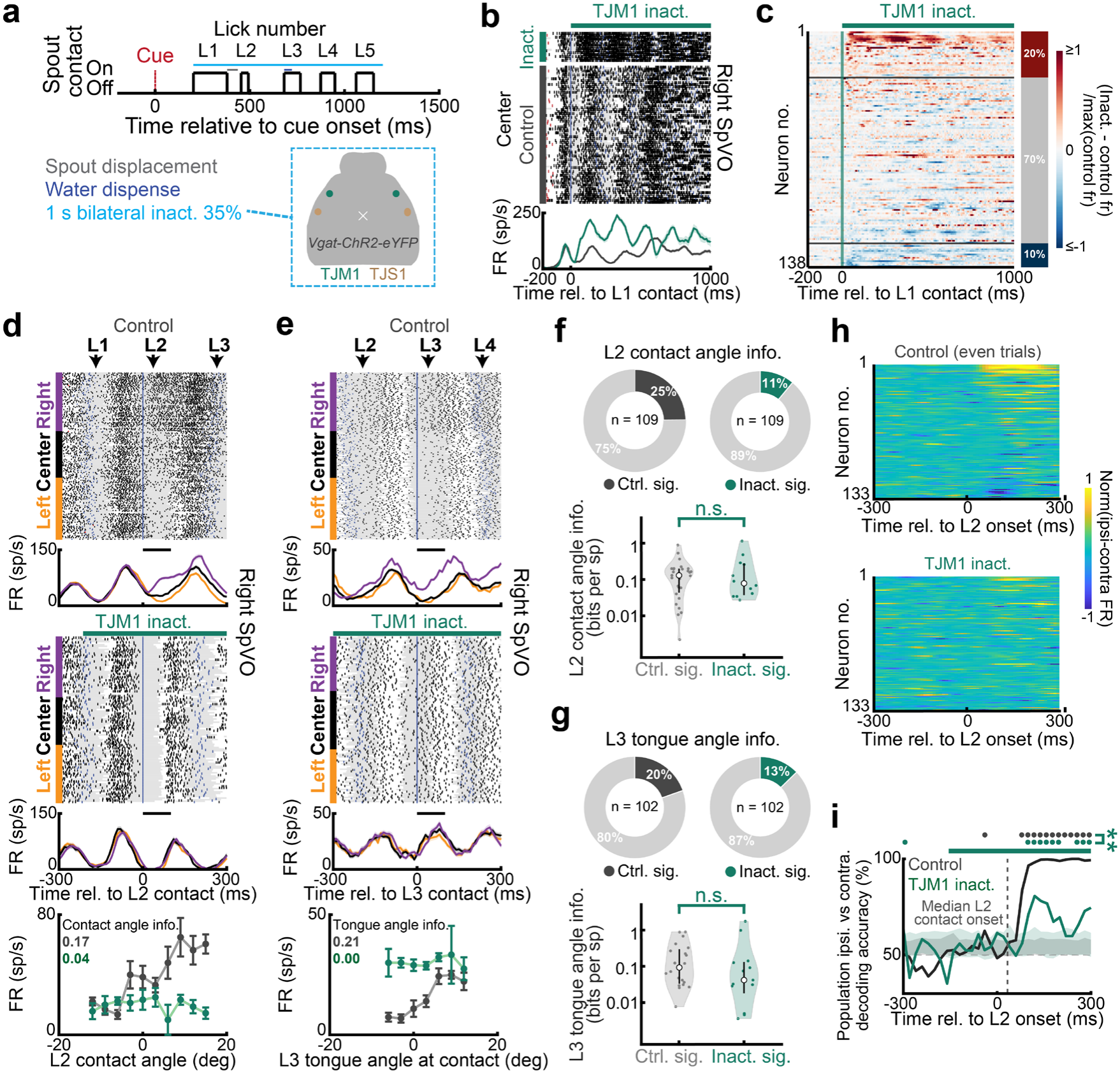
TJM1 inactivation diminishes sensorimotor signals in the trigeminal nucleus (TN). **a,** Trial. Tongue–jaw primary motor (TJM1) or tongue–jaw primary somatosensory cortex (TJS1) was bilaterally inactivated at L1 contact onset for 1,000 ms (light blue bar). **b,** Example TN neuron on control trials (dark gray) and TJM1-inactivated trials (TJM1 inact., dark green), sorted by trial number. Center trials only. **c,** Heatmap of TN neurons recorded during TJM1 inactivation (n = 138 single neurons, 3 mice, 18 sessions), grouped by significant excitation (dark red, n = 27), suppression (dark blue, n = 14), or no modulation (gray, n = 97) in the 100 ms after inactivation onset. Two-sample t-test. Sorted by maximum modulation depth. **d,** Example neuron in control trials (top) and TJM1-inactivated trials (middle), grouped by trial type and sorted by L2 contact angle. Bottom, firing rate (FR) versus L2 contact angle. Contact info., Skaggs information about L2 contact angle (bits per spike). Mean ± s.e.m. Black lines, 100 ms analysis window. **e,** Same as **d** but for third-lick (L3) tongue angle. **f,** Percentage (top) of neurons with significant L2 contact information and their score (bottom) in control (n = 27, median 0.1335, IQR [0.0451, 0.2040]) and TJM1-inactivated (n = 12, 0.0803 [0.0383, 0.2821]) trials. Total n = 109 neurons after trial number and range matching. Bottom, white dot, median; vertical black bar, IQR. P = 0.9636; two-sided Wilcoxon rank-sum test. **g,** Same as **f**, for L3 tongue angle information. Significant in control trials, n = 20, 0.0953, [0.0344, 0.3034]; significant in TJM1-inactivated trials, n = 13, 0.0427, [0.0187, 0.1335]. P = 0.3289. **h,** Normalized ipsilateral (ipsi) minus contralateral (contra) firing rate in even control trials (top) and TJM1-inactivated trials (bottom). Sorted by mean ipsi–contra firing rate difference 100 ms after L2 onset on odd control trials. **i,** Population decoding of spout position relative to the recording side. Support vector machine; n = 106 including multiunits (Methods). Dots, windows significant against the permuted null (shading; P < 0.05). Bracket compares mean decoding accuracy within 300 ms after L2 onset, control versus inactivated trials (P = 0.001). Trial number matched. One-sided permutation test. n.s., not significant; **P < 0.01. Rasters: shading, bootstrapped s.e.m.; dark green line, inactivation period.

Mice still re-aimed toward left and right spouts on L3 and L4 during inactivation of either area (Extended Data Fig. 8b–e, Supplementary Table 6), consistent with our previous findings that touch-guided re-aiming does not require cortex^9^. TJM1 inactivation, however, modestly reduced the angular magnitude of re-aiming (Extended Data Fig. 8b,c, Supplementary Table 6).

TJM1 inactivation modulated 30% of TN neurons in the 100 ms after L1 contact on center trials (41/138 neurons, 18 sessions, 3 mice), with more neurons excited (20%, 27) than suppressed (10%, 14; Fig. 3b,c), consistent with descending inhibition of primary sensory nuclei^18,28,48^. TJS1 inactivation modulated fewer neurons (19% of 88 neurons; 11 excited, 6 suppressed; Extended Data Fig. 8g,h). To test if changes in TN representations were explained by cortical inactivation or by kinematic consequences of cortical inactivation, we added inactivation as a predictor to encoding models that already included contact, tongue position, lick kinematics and lick number (Extended Data Fig. 8i; as in Fig. 2h). TJM1 inactivation was a significant predictor in 53% (55) of 104 neurons (≥ 8 trials per trial type reaching L5 required), whereas TJS1 inactivation was significant in fewer neurons (31%, 14/45 neurons; same criteria as TJM1 inactivation) and made smaller contributions (Extended Data Fig. 8j,k). Thus, TJM1 shapes TN representations beyond its effects on movement.

Though TN representations of L2 contact site and L3 tongue-aiming direction could in principle be inherited entirely from afferent inputs from the trigeminal ganglion^31^, TJM1 inactivation removed these selectivities in many neurons (Fig. 3d,e). To quantify this while controlling for kinematics, we matched trial numbers and the range of contact sites or tongue positions between control and inactivated trials before computing Skaggs information. During TJM1 inactivation, fewer neurons carried significant information about L2 contact (25% [27] on control trials versus 11% [12] on inactivated trials; total n = 109 after trial number and range matching; Methods) or L3 tongue position (20% [20] versus 13% [13]; n = 102; Fig. 3d–g). Among the neurons that still carried significant information during inactivation, information values were similar to those of neurons with significant information on control trials (Fig. 3f,g). TJM1 inactivation therefore reduced the number of informative neurons, not the amount of information each remaining neuron carried. At the population level, left versus right firing-rate differences were smaller (Fig. 3h), and decoding of spout location after L2 was significantly reduced (SVM; Fig. 3i). TJS1 inactivation affected neither measure (Extended Data Fig. 8l–q), and lick-phase locking was preserved during inactivation of either area (Extended Data Fig. 8r,s), consistent with a brainstem origin of the lick rhythm^49,50^. Together these data show that TJM1, but not TJS1, contributes to contact, tongue-position and spout location signals in TN.

We next tested the impact of cortical inactivations on cognitive signals in TN. During TJM1 inactivation, many neurons lost their persistent spout-location signal after L2 (Fig. 4a-e). This loss could simply reflect altered kinematics. After re-aiming, the tongue occupies different positions on left and right trials, so a neuron that tracked tongue position alone would appear to remember the spout. To separate memory from kinematics, we time-warped each trial from L2 to L5 and, in each time window, asked whether spout location could be decoded from each neuron’s firing and from tongue position (AUC; Fig. 4b). This identified windows in which tongue position specified the spout, and windows with the tongue inside the mouth, where it could not.

**Figure 4.**
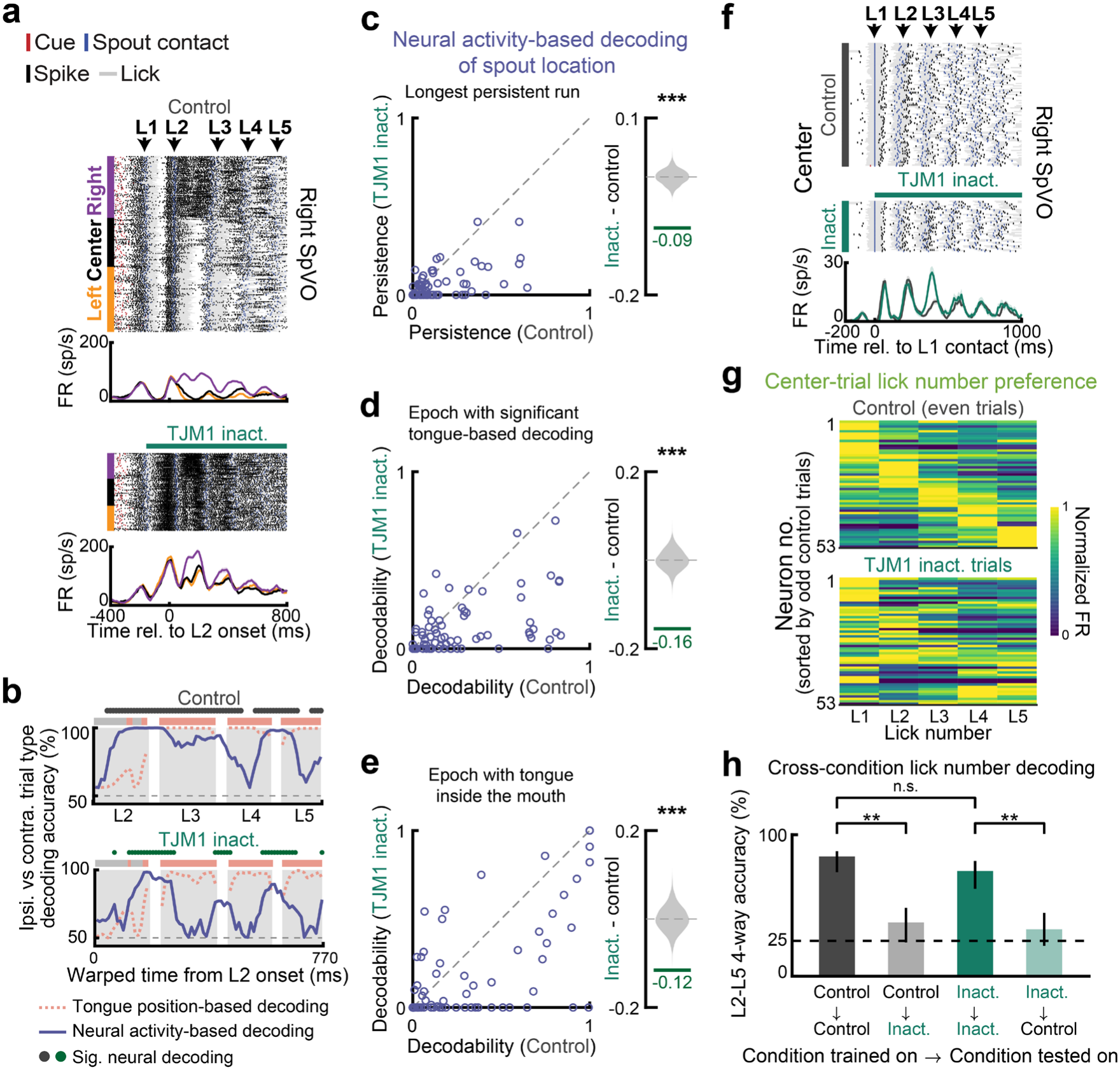
TJM1 inactivation disrupts cognitive signals in the trigeminal nucleus (TN). **a,** Example neuron in control trials (top) and TJM1-inactivated trials (TJM1 inact., bottom). Rasters grouped by trial type (left, orange; center, black; right, purple) and sorted by second-lick (L2) contact angle. **b,** Same neuron as **a**. Decoding (area under the receiver operating characteristic curve [AUC]) ipsilateral (ipsi) versus contralateral (contra) spout location from firing rate (solid dark blue line) or tongue position (dotted pink line) in control (top) and inactivated (inact.; bottom) trials. Time is warped within each lick (gray shading, onset to offset) and between licks. Bars, epochs with the tongue outside the mouth when tongue position did (pink) and did not (gray) decode spout location. White gaps, tongue inside the mouth. Dots, windows with significant neural decoding against the permuted null. **c,** Persistence of neural decoding (the longest continuous run of significant decoding, as a fraction of the time-warped L2–L5 window) in inactivated versus control trials (left). Right, mean differences against the permuted null. **d**,**e**, Same as **c**, for the fraction of windows with significant neural decoding in epochs with significant tongue-based decoding (**d**, pink bars in **b**), or when the tongue was inside the mouth (**e**, white gaps in **b**). For **c–e**, n = 74 neurons. Trial number matched. One-sided permutation tests; P < 0.001. **f,** Example TN neuron on control (dark gray) and inactivated trials (dark green), sorted by trial number. Center trials only. **g,** Normalized firing rate across lick numbers in center trials of even control trials (top) and TJM1-inactivated trials (bottom), sorted based on lick number preference in odd control trials. n = 53 neurons with significant firing rate difference across licks in center trials (one-way ANOVA). **h,** Lick number (L2–L5) decoding accuracy (multinomial logistic regression) for decoders trained on one condition and tested in either the same or the other condition (n = 82 neurons including multiunit activity; Methods). Dashed line, chance (25%). Vertical black bar, bootstrapped 95% confidence interval. Brackets, two-sided permutation tests. For **a**, **f**, shading, bootstrapped s.e.m. FR, firing rate. n.s., not significant; *P < 0.05; **P < 0.01; ***P < 0.001. Exact statistics (**h**) in Supplementary Table 7.

TJM1 inactivation significantly reduced neural decoding of spout location both when measurable tongue position specified the spout and when the tongue was inside the mouth (Fig. 4c-e; n = 74 neurons with ≥ 8 trials per trial type per condition reaching L5). Left and right neural population trajectories were less separated during TJM1 inactivation (Extended Data Fig. 9f). TJS1 inactivation resulted in none of these effects (Extended Data Fig. 9a–e,g). Thus, TJM1 contributes to a persistent representation of spout location in TN that is not explained by kinematics. We cannot rule out the possibility that unmeasured movements contributed to an embodied memory of spout location.

Previous-trial spout location could not be decoded before the cue in mice from the sessions in which TJM1 or TJS1 was inactivated, even on control trials, unlike in mice without inactivation (Extended Data Fig. 9h–k; n = 3 versus 5 mice; one-sided permutation test, P = 0.018).

TJM1 inactivation also altered lick-number coding. Neurons with a consistent lick number preference on control trials often remained lick-number-locked on TJM1 inactivation trials, but shifted their lick number preference (Fig. 4f,g). Decoders trained on control trials failed to predict lick number on inactivation trials, and vice versa. Decoders trained and tested within inactivation trials, however, performed as well as those trained and tested within control trials (Fig. 4h; Supplementary Table 7; n = 82 units). Lick number was therefore still encoded in TN during TJM1 inactivation, but by a different pattern of activity. Population geometry and encoding models gave consistent results: lick-number states remained separable (Extended Data Fig. 10d,e), but their coding direction rotated (Extended Data Fig. 10d,f), and lick number remained a significant predictor in an even larger fraction of neurons during TJM1 inactivation (Extended Data Fig. 10j,k; Supplementary Table 7, Supplementary Table 8). In contrast, TJS1 inactivation did not change the pattern of lick number encoding, with decoders trained and tested across control and inactivated conditions performing similarly well (Extended Data Fig. 10, Supplementary Table 7, Supplementary Table 8). Lick number was a weaker predictor but remained significant under TJS1 inactivation in a similar fraction of neurons (Extended Data Fig. 10j,l,n).

Finally, mixing persisted during TJM1 inactivation when we fitted encoding models separately to control and inactivated trials (Extended Data Fig. 10j,k; Methods). Of the neurons that encoded contact, 18 of 20 on control trials and 9 of 10 on inactivated trials also encoded tongue position or lick number. Neurons encoding all three signals were more common than expected by chance in both conditions (control, 10 observed versus 1.9 expected; inactivated, 5 versus 0.4; Bonferroni-corrected P = 0.0004 for each; n = 102; Methods).

Together, these results show that TJM1, but not TJS1, shapes sensorimotor and cognitive signals in TN. However, the mixing of representations in single neurons persists during cortical inactivation.

## Discussion

In hierarchical models of sensory processing, neurons at the lowest levels encode events at the periphery^6–8^, and afferent signals are mixed with task variables only as they ascend to cortex^10,11^. Here we report that pure touch signals were nearly absent in TN, where primary afferents first reach the brain. Single TN neurons combined contact with tongue position, lick phase and lick number, and could encode a memory of spout location that spanned interlick and intertrial intervals. Inactivation of motor, but not sensory, cortex reduced touch and tongue-position information, weakened the memory of spout location and reorganized the code for lick number. To our knowledge, this is the first report of such extensive mixing of sensory, motor and task signals in single neurons of a primary sensory nucleus, and the first evidence that cortex shapes short-term memory signals there.

Afferent signals are known to mix at early stages. Dorsal horn, cuneate and trigeminal neurons combine tactile, proprioceptive and self-motion signals^12–14,16,20^, and primary afferents can combine touch with movement^51^ and extract edge orientation^52^. Isolated task-related signals have also been reported, including responses to visual cues in the medullary dorsal horn^17^, preparatory activity in spinal interneurons^53^, sequence-dependent tuning in jaw proprioceptive afferents^44^ and sensory predictions in the brainstem and visual thalamus^54^. We extend this work by showing that touch and task signals converge on single TN neurons, where contact was almost always combined with tongue position, lick phase or lick number, and that these signals depended on motor cortex. Cortical inputs can bidirectionally set the gain of sensory responses in primary sensory nuclei^18,25,26,28^. Consistent with descending inhibition^28,55^, TJM1 inactivation excited more TN neurons than it suppressed. It also reduced the number of neurons encoding contact site (25% versus 11%) or tongue position (20% versus 13%). In the dorsal horn, facilitation of touch arises from somatosensory cortex^25^. Here, enhancement of task-relevant sensory signals depended on motor cortex, and TJS1 inactivation had little effect. The loss of memory and the reorganization of lick-number coding fit the content of motor cortical activity, which carries motor plans, short-term memory and trial outcome^39–41,56^. TJM1 could act through its direct projection to TN or through the latSC or cerebellum^37,57^.

Short-term memory requires recurrent neural dynamics^40^. Our data place TN in such a loop: TN carried the memory of spout location, and inactivating TJM1 disrupted it. Yet we did not track the tongue inside the mouth, or the jaw, lips, whiskers or breathing, and uninstructed movements contribute to task-related activity^38,58,59^. The memory of spout location could be partly embodied^60,61^, held for seconds in posture and returned to TN as reafference^62^. Silencing TN while recording in cortex will test whether TN, and any reafferent signals it relays, are essential parts of this loop^63^. Lick-number coding could likewise be inherited in part from jaw proprioceptive afferents^44^. But TJM1 inactivation, and not TJS1 inactivation, reorganized this code, so we find that any afferent contribution is under motor cortical influence.

Mixing in single TN neurons could have two advantages. First, it could allow flexible readout. Mixed selectivity produces high-dimensional activity from which downstream areas can extract different variables^45,46,64^. TN projects to the latSC, thalamus, cerebellum and premotor and motor nuclei^33–37,57,65–67^, and each target may read out a different subspace^68^. Consistent with this, pure contact signals were twice as common in the latSC as in TN, the opposite of a hierarchy in which signals start pure and become mixed as they ascend. The latSC could recover contact from the mixed TN population, although the TN neurons that project to it may be a less mixed subpopulation, or it may receive touch through other routes.

Second, mixing at the first central synapse could speed the touch-driven corrections that prevent choking during eating. Fast responses that take context into account are usually attributed to a transcortical loop^69–73^. Our data suggest an alternative: cortex could continuously load primary sensory nuclei with posture and task information, so that they can compute an informed correction as soon as touch arrives^12,28,53,63,74–76^. Consistent with this, spout memory and lick number were present in TN before each contact, and contact signals emerged within 20 ms in some neurons. Re-aiming was only modestly reduced by TJM1 inactivation, so the cortex-dependent signals may matter most when the correct response depends on context or memory. Mice use their tongues in many behaviors, including grooming, pup retrieval and chewing different foods. Our finding of cortex-dependent signals in TN raises the possibility that the behavior an animal is engaged in will be decodable from TN activity alone, in ways not explained by afferent input.

Together, our results indicate that models of touch-guided behavior should treat primary sensory nuclei as stages where touch is already combined with a wide range of task variables, under cortical control.

## Methods

### Mice and surgery

All procedures conformed to NIH guidelines and were approved by the Cornell Institutional Animal Care and Use Committee, an AAALAC-accredited institution. Male and female mice over 11 weeks old were individually housed under a 12 h-12 h light-dark cycle and tested in the dark phase (8 Slc32a1^tm^^2(cre)Lowl/MwarJ^ (*Vgat-Ires-cre*) mice, JAX, 028862; 7 C57BL/6J mice, JAX, 000664; 3 VGAT-ChR2-eYFP mice, JAX, 014548). Numbers of animals were chosen in accordance with ethical constraints and field standards. Mice under water deprivation received 1 mL of water daily either during behavioral tasks or in the form of supplementary water.

Mice were anesthetized with isoflurane (5% for induction and 2% for maintenance). Fur was trimmed to expose the scalp and the head was fixed in a stereotaxic apparatus (Kopf Instruments and Leica Biosystems). The scalp was cleaned with 70% ethanol and betadine before incisions. During surgeries, negative toe pinch and constant breathing monitoring were performed to ensure proper anesthesia. An electric heat pad was used to maintain body temperature and ocular ointments were applied to keep eyes moisturized. Buprenorphine (0.05 mg kg^−1^, SQ) was injected pre-operatively as an analgesic, and enrofloxacin (5 mg kg^−1^, SQ) and carprofen (5 mg kg^−1^, SQ) were injected post-operatively.

For TN perturbation, AAV1-hSyn1-SIO-stGtACR2-FusionRed (Addgene) was bilaterally injected into SpVO (-6.0 to -6.1 mm AP, ±1.8 mm ML, 60 nl each at -5.3 and -4.9 mm DV)^9^ of Vgat-Ires-cre mice and 200 μm optic fibers (0.22 NA, Doric Lenses) were implanted over the same site at -4.5 mm DV. For photovalidation of TN perturbation, only the virus was injected but no fibers were implanted.

For cortical inactivation, 400 μm optic fibers (0.39 NA, Doric Lenses) were implanted over TJM1 (1.8 mm AP, ±2.6 mm ML) or TJS1 (0.3 mm AP, ±3.7 mm ML)^47^ at a 24 or 30° tilt from the midline in the coronal plane. Two mice were implanted over both TJM1 and TJS1 and one only over TJM1.

For TN retrograde tracing, 100 nL of AAVretro-CAG-tdTomato (Addgene) was unilaterally injected into SpVO (-6.1 mm AP, ±1.75 mm ML, -5.0 mm DV). We waited at least 4 weeks before proceeding to histology.

For all mice in acute electrophysiology experiments, fiducials were marked over -6.1 mm AP, ±1.75 mm ML and additional fiducials were also marked as references for insertion coordinates later. The skull was then covered with a thin layer of clear cement allowing the visualization of fiducials underneath. After mice were trained in the behavioral task, a craniotomy was made over TN 12-14 h before the first recording session and a silver wire soldered onto a gold pin (A-M Systems) was implanted at approximately -2.5 mm AP, 0.75 mm ML, -4.5 mm DV as a reference.

In all surgeries, all coordinates were measured relative to bregma and the craniotomies were covered with silicone gel (Kwik-Cast, World Precision Instruments). Mice in the TN perturbation and cortical inactivation experiments were all implanted with a custom-designed, 3D-printed headplate^77^ cemented (Metabond, Parkell) onto the skull. Water deprivation usually started 3-5 days after surgeries.

### Histology

Mice were injected with a lethal dose of intraperitoneal sodium pentobarbital and transcardially perfused with 1× PBS and subsequently 4% paraformaldehyde (Electron Microscopy Sciences) in 1× PBS (Corning). The brain was extracted and sectioned to 100 μm slices with a Leica VT1000 S vibratome. Slices were mounted with PVA-DABCO (Sigma Aldrich) or Fluoromount-G with DAPI (ThermoFisher) and imaged on a Zeiss LSM710 or LSM980 confocal microscope.

### Behavior setup

The behavioral setup was the same as previously developed^9,32^. Briefly, mice were head-fixed and the videos of their tongue and lower face were acquired at 1000 Hz frame rate with a Phantom VEO 410L camera and a Nikon 105 mm f/2.8D AF Micro-Nikkor lens, illuminated by an 880-nm-wavelength IR strobe (AOS Technologies, manufacturing discontinued) or 850-nm-wavelength infrared ring light (Smart Vision Lights). Imaging from the side and bottom view was achieved with a mirror (Thorlabs, ME1S-P01 1′′) at 45° underneath the face (Fig. 1a). An audio cue (Med Associates) and a blue LED light (Amazon) masking optogenetics were on during the entire trial. Water was dispensed by a 24 V or 5 V solenoid valve (The Lee Company) through a stainless-steel spout with a 0.072 inch outer-diameter (Small Parts). Spout contacts were detected with a capacitive touch sensor (Atmel) during training and a custom-made analog lick sensor^78^ during electrophysiology recordings to reduce electrical noise. The spout was mounted on two orthogonally positioned linear motors (Faulhaber) on guide rails (McMaster-Carr), one in the mediolateral (ML) direction and the other in the anteroposterior (AP) direction. Control of these components was achieved through custom LabVIEW codes run on field-programmable gate array (FPGA, NI sbRIO-9636 or −9637)-based acquisition systems.

### Behavioral training and tasks

Behavioral training and tasks were similar to those previously described^9^. Briefly, behavioral training started after the weight of water-deprived mice stabilized at around 75-80% of the original weight. Mice were habituated to the head-fixation behavioral setup for 1-3 days and initially trained to associate cues with a water reward. At this stage, water was initially dispensed after cue onset regardless of contacts and then transitioned to be dependent on one, two, and eventually three contacts. The purpose of this design was to encourage mice to lick the spout and mice usually learned the contact-water association within 3-7 days. Additionally, mice were trained to refrain from contacting the spout during intertrial intervals (ITIs) with a randomly drawn duration. A spout contact within 1 s before a cue would start a new ITI. After mice contacted the spout in this window on fewer than approximately 10% of trials and triggered reward on at least approximately 90% of trials (usually in 1-3 weeks), we transitioned mice to the lick re-aiming task. With the exception of the cue response analysis, we defined lick numbers (L1, L2, etc.) relative to the first lick that contacted the spout after the cue. For the cue response analysis, L1 was defined as the first lick protruded after the cue, regardless of spout contacts.

For the lick re-aiming task, the spout was laterally displaced by ∼1.1 mm after L1 (left, 33-35% of trials; right, 33-35%; center, 30-33%). For lateral positions, the spout was also moved closer along the AP axis to keep the radial distance of the spout to the jaw similar. Subsequently, after L3 contact offset, the spout was moved back to the center in 35% of trials (the recentering trials; Extended Data Fig. 7a). The AP position of the recentered spout was calibrated for each mouse to ensure a left or right protrusion on L4 could still contact the recentered spout. In non-recentering trials, the spout remained in the same position after L1 for the remainder of the trial and moved to the starting center position at the onset of the no-spout-contact window described above. All experiments had this recentering phase of the task with the exception of the TN perturbation experiment. For 3 sessions, recentering happened after L4 contact offset instead and they were excluded from recentering-specific analyses (Extended Data Fig. 7).

To ensure mice could not see, hear, or whisk the spout, we placed it ∼3 mm underneath the snout, used the audio cue also as a masking sound for the already quiet motors, and trimmed the whiskers and facial hair every 2-4 days.

Most mice exhibited at least some left/right re-aiming upon initial introduction of the paradigm and were trained for 1-3 weeks to ensure left and right re-aiming on L3. Recentering tended to be easier and required no more than 1-2 days of training. During the training phase, we did not allow more than two consecutive left or right trials to avoid directional biases and increased the limit to six only during experiments.

### Optogenetics

Laser diodes (LDFLS_450–450, Doric Lenses) delivered light through 200 μm, 0.22 NA or 400 μm, 0.43 NA, lightly armoured metal-jacket patch cords (Doric Lenses) to implanted optic fibers. Laser delivery was bilateral, using an optical rotary joint splitter (FRJ_1×2i_FC-2FC_0.22, Doric Lenses) or using two output channels on the light source. Laser power was calibrated to 10 mW using an optical power meter (Thorlabs) for all experiments. Laser delivery was triggered by L1 (cortical inactivation) or L2 (TN perturbation) contact onset using the FPGA for real-time closed-loop control. Analog inputs drove the light sources with a square wave with a 50 ms ramp down. For all cortical inactivation experiments, the square wave lasted 1,000 ms, covering the lick bout through L5 on most trials (all L4s and 80.2% of L5s). For in-task photovalidation experiments and five out of the six mice in the TN perturbation experiment, the square wave lasted 500 ms to ensure L3 occurred during perturbation. For one mouse in the TN perturbation experiment the square wave lasted 250 ms. All six mice in the TN perturbation experiment were analyzed together except for the analysis on protrusion probability within 500 ms from laser onset.

Out-of-task photovalidation was done after in-task photovalidation finished on a given day, when the mouse was satiated and no longer responded to cues. We followed the same intertrial interval distribution as our behavioral task and delivered a 500 ms square wave with a 50% probability. Auditory cue was omitted but the masking LED light was on during the trial. We performed a minimum of 60 trials in each session of out-of-task photovalidation.

### Acute electrophysiology

Extracellular recordings were performed with 64-channel silicon probes (ASSY-77 H2, or ASSY-77 H6 with a 200 μm fiber, Cambridge Neurotech). Voltage signals were amplified, filtered, and digitized (16 bit) on a head-stage (Intan Technologies), recorded on a 512-channel

Intan RHD2000 recording controller (sampled at 20 kHz) and stored for offline analysis. We sampled a wide range of TN and adjacent regions (Fig. 1f) and accessed the posterior region of SpVI with a 14.5° tilt in the sagittal plane, advancing the tip in an anterior-to-posterior direction. During TJM1 or TJS1 inactivation, we sampled TN sites mostly within the anteroposterior extent of SpVO while also including the posterior PrV and the anterior SpVI (Extended Data Fig. 8f). We accessed the anterior region of SpVO and PrV with an 11° tilt in the sagittal plane, advancing the tip in a posterior-to-anterior direction. After the probe was inserted, 2% low-melting-point agarose (A9793–50G, Sigma-Aldrich) in 1× PBS was pipetted to cover the craniotomy and the headplate, to minimize brain movement and connect to the reference wire. Additional PBS was pipetted onto the agarose to prevent drying. After each session, the craniotomy was filled with Dura-Gel (Cambridge Neurotech) and topped with Kwik-Cast silicone gel. Probes were dyed with a lipophilic dye (DiI or DiD, Thermo Fisher Scientific) before each session for histological verification of recording sites. Five to twelve recordings were made from each hemisphere.

### Lingual kinematics and contact tracking

Lingual segmentation and kinematics analysis were performed as previously described^9,32^. Briefly, we used a semantic segmentation convolutional neural network (U-NET) to segment the tongue from each frame of 1000 Hz videography. Tongue segmentations in the side and bottom views were used to reconstruct a visual hull of the tongue. From the 3D reconstruction we identified the tongue centroid and implemented a two-step search process to locate the tongue tip. We also used the 3D volume change to define the lick phases: 1) protrusion as the first moment of detecting the tongue out of the mouth to the first minimum of volume change rate; 2) retraction as the last minimum of volume change rate to the last moment of detecting the tongue out of the mouth; 3) corrective submovements (CSMs) as protrusion offset to spout contact onset; 4) spout submovement as spout contact onset to retraction onset.

For calculating tongue kinematics, we computed speed as the one-sample difference in the position vector, acceleration as the one-sample difference in speed, and pathlength as the integration of speed over the full lick duration. Number of acceleration peaks was calculated with the findpeaks function in MATLAB. The facial midline was defined as the line through the midpoint of incisors and the midpoint between the nostrils. The facial fiducial was defined as the intersection of the facial midline and a perpendicular line passing through the base of the jaw. Tongue position was computed as the angle between a vector pointing from the facial fiducial to the tongue tip, and the midline.

Spout contact localization was also performed as previously described^9^. Briefly, we used spout location in videos and command voltages sent to the motors to compute the spout location in reference to the video frames. We reconstructed the spout as a cylinder with a 0.072 inch outer-diameter and embedded it in the same space as the 3D visual hull reconstruction of the tongue, during spout-contact events determined from the touch sensor data. Contact voxels were defined as tongue voxels within one voxel away from spout voxels. For encoding models, contact location in 3D was computed as the centroid of the contact voxels relative to the tongue tip. Additionally, we also computed the contact angle on the tongue as the angle between a vector pointing from the facial fiducial to the tongue tip, and a vector pointing from the facial fiducial to the contact centroid.

In analysis of tongue kinematics and contact angles, we excluded trials where the tongue contacted the spout more than once on any lick before the lick analyzed, or where the tongue missed the spout after L1. For TN perturbation and cortical inactivation, we analyzed the difference between control and perturbation or inactivation conditions using a two-sided hierarchical bootstrap test.

### Spike sorting

Extracellular voltage traces were notch-filtered at 60 Hz, automatically spike-sorted with Kilosort2 or Kilosort 2.5 (https://github.com/MouseLand/Kilosort)^79^ and manually curated with Phy2 (https://github.com/cortex-lab/phy). For sessions with high noise, the data was denoised (https://github.com/YY535/DenoiseDat) before being inputted into Kilosort. Clusters with non-physiological or inconsistent waveforms, low signal-to-noise ratio, or auto-correlograms indicating cross-contamination were discarded and not included in any analysis. For analyses with single neurons, we only kept clusters with less than 2% ISI violation, defined as incidences where consecutive spikes occurred within 1 ms. For population-level analyses, we did not apply this criterion. A threshold of 8 minimum trials per left, center, right trial types, defined by L2 spout location, was used to exclude neurons before any analysis-specific additional requirements as described below. With the exception of analyses examining previous trial type encoding and cue-locking, all other analyses excluded neurons with a firing rate less than 1 Hz during the trial period. For optogenetic experiments, the 1 Hz firing rate threshold was applied to the condition (control or inactivated) with the higher firing rate.

#### Electrophysiology analysis

##### Event-aligned single-neuron testing

Rate histograms of example neurons were computed by aligning spikes to a specific event and binning them into 10 ms bins. The binned activity was causally smoothed by calculating the moving average of the three preceding bins in time.

To determine whether spiking activity of a single neuron was modulated by an event, we computed firing rate in a time window relative to the specific event on each trial and tested the difference with a t-test for two conditions and a one-way analysis of variance (ANOVA) for more than two conditions (P < 0.05 unless otherwise noted). A minimum of 8 trials per condition for each neuron was required unless otherwise noted.

For L2 selectivity (Fig. 1g, i, j; Extended Data Fig. 3a, b), ANOVA across left, center, and right trial types was run on firing rate in the 100 ms after L2 contact onset. Tukey’s HSD was performed post hoc on neurons significant in ANOVA to determine side preference of each neuron. At least one pairwise comparison had to be significant for a neuron to be defined as significantly L2 modulated. A neuron was defined to be selective for a single trial type if its firing rate in that trial type was higher than that in the other two. A neuron was defined to be selective for two trial types if its firing rate in those two trial types was higher than in the third but did not differ between the first two trial types.

For L2 divergence latency (Fig. 1k), ANOVA across left, center and right trial types was run in each of the six 20 ms time windows spanning -20-100 ms relative to L2 contact onset and Bonferroni-corrected (*P* < 0.05/6). Only neurons significant in the L2 selectivity analysis were included. Divergence latency was defined as the earliest significant window after L2 contact onset and neurons with no significant window or with a significant pre-L2-contact-onset window were excluded.

For cue modulation (Fig. 2d, Extended Data Fig. 4e), a paired t-test compared firing rate in the 150 ms before cue onset and that in the 150 ms after cue onset. The sign of the difference determined excitation and suppression. For cue-locked neurons, spikes were counted in 25 ms sliding windows with a 5 ms step size, starting at cue onset. A one-sided (same direction as the modulation) paired t-test compared firing rate in each window against the firing rate in the 150 ms before the cue (P < 0.05). We required 11 consecutive significant windows to define the onset of modulation, which was the left edge of the 11 consecutive windows (Extended Data Fig. 4f). Eleven consecutive windows were chosen as they span three non-overlapping 25 ms windows.

For pre-cue divergence by previous trial (Fig. 2f), ANOVA across left, center and right trial types of the previous trial was run on firing rate in the 1 s window before the cue. Trials with licks in this window were excluded. At least one pairwise comparison had to be significant for a neuron to be defined as significantly modulated by previous trial type.

For lick number preference (Fig. 2g, Fig. 4g, Extended Data Fig. 10b), ANOVA across lick numbers (L1-L5) was run on firing rate in the 50 ms window after protrusion onset of each lick in center trials only.

For L4 modulation (Extended Data Fig. 7d,h,i), ANOVA across left non-recentering, left recentering, right non-recentering, and right recentering trial types was run on firing rate in the 100 ms after L4 contact onset. Tukey’s HSD was performed post hoc on neurons significant in ANOVA. At least one pairwise comparison had to be significant for a neuron to be defined as significantly L4 modulated. Only neurons with at least 8 trials for each L2 fakeout × L4 recentering trial type were included. For Extended Data Fig. 7d, the previously recorded latSC dataset^9^ was reanalyzed.

For cortical inactivation (Fig. 3c, Extended Data Fig. 8h), a two-sample t-test compared firing rate in the 100 ms after laser onset between control and manipulated trials in the center trials only. The sign of the difference determined excitation and suppression.

For photovalidation of TN perturbation (Extended Data Fig. 2b,e), a two-sample t-test compared firing rate in the 5-100 ms after laser onset between control and inactivated center trials only. The window started at 5 ms after laser onset to avoid potential photoartifacts. The sign of the difference determined excitation and suppression. For excited and suppressed neurons, spikes were then counted in 25 ms sliding windows with a 5 ms step size, starting from 5 ms to 750 ms after laser onset. A one-sided (same direction as the modulation) two-sample t-test compared across perturbed and control trials (P < 0.05). We required 11 consecutive significant windows to define the onset of modulation, and then 11 consecutive non-significant windows to define the offset (Extended Data Fig. 2c,f), similar to the calculation of cue response latency as described above. The fraction of suppressed and excited neurons was computed in each window.

##### Contact location and tongue position information

Similar to our previous work^9^, we analyzed contact and tongue position information carried by TN neurons (Fig. 2a,b, Fig. 3d-g, Extended Data Fig. 8l-o) by adapting an analysis originally developed for spatial information carried by hippocampal place cells^80^. L2 contact angle and L3 tongue position angle at contact onset, as described above, were binned into 17 bins of 3 degrees, spanning −25.5 degrees to 25.5 degrees. Firing rate was computed in the 100 ms after L2 or L3 contact onset respectively. Bins with fewer than 3 trials were discarded and neurons with fewer than 4 bins or zero spikes in the analysis window were excluded. Information score was computed using the following equation, where N is the total number of bins, pᵢ the probability of occupancy of the ith bin, λᵢ is the firing rate in the ith bin, and λ is the mean firing rate of the neuron:

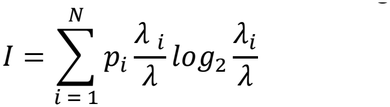

To examine significance, we randomly permuted contact or tongue position angle against the binned firing rates 1,000 times and an information score was determined to be significant if the observed information score was greater than the 95th percentile of its permuted null.

For cortical inactivation analyses, we additionally matched the trial number and occupancy range between control and inactivated conditions. For each bin, the smaller of the control and inactivated trial numbers was drawn for both conditions. We again excluded bins with fewer than 3 trials and neurons with fewer than 4 bins. Not all single neurons in the inactivation experiments passed this criterion (TJM1, n = 109 neurons for L2 contact angle, 102 for L3 tongue position angle; TJS1, n = 88 for both). We repeated this process 100 times and reported the information score as the median of the repetitions. The permutation test was performed on the repetition closest to the median. Information scores across control and inactivated trials were compared with a two-sided Wilcoxon rank-sum test.

##### Contact and tongue position correlation

Similar to our previous work^9^, L4 contact angle and L4 tongue position angle at contact onset, as described above, were each binned by 3°. Bins with fewer than 3 trials were discarded, and all neurons in our analysis had at least 4 bins. Firing rate was computed in the 100 ms after L4 contact onset and averaged within each angle bin. Neurons with a mean firing rate of less than 3 Hz in this window were excluded. Also, only neurons with at least 8 trials for each L2 fakeout × L4 recentering trial type were included. The same inclusion criteria were applied to both the TN and the reanalyzed latSC^9^ dataset. Three TN sessions were additionally removed because spout recentering happened after L4 instead of L3. For contact and tongue position angles separately, we computed the squared Pearson correlation (R²) between the binned angles and the corresponding firing rates. A correlation was considered significant if the observed R² was greater than the 95th percentile of a null distribution obtained by permuting firing rates across trials with respect to the angle 1,000 times.

##### Cue-locking

Neurons with significant cue modulation may be better locked to the cue or L1 (Extended Data Fig. 4). To dissociate these two possibilities, we leveraged the natural trial-to-trial variability and median-split all trials with L1 into fast-L1 and slow-L1 halves based on L1 protrusion latency relative to the cue. We computed the difference between rate histograms of the two halves over the 150 ms after cue onset when aligned to the cue (D_cue), and over the 150 ms before L1 protrusion onset when aligned to L1 protrusion onset (D_L1). We reasoned that if a neuron was locked to cue or L1, the rate histogram difference should be smaller when aligned to that event than when aligned to the other event. We therefore computed D_L1 -D_cue for each neuron over 10,000 bootstraps. A neuron was defined as cue-locked if the 95% bootstrapped confidence interval was above zero and L1-locked if below zero. For neurons with a 95% bootstrapped confidence interval that included zero, we conservatively defined them to be indissociable.

##### Lick-cycle phase locking

To examine how tightly single neuron activity was locked to lick-cycle phase (Fig. 2c, Extended Data Fig. 8r,s), we converted the interval between consecutive protrusion onsets to a phase between 0 and 2π and analyzed the L2-L3 lick cycle (median duration 191 ms). L2-L3 was chosen because it was the first full cycle after the onset of cortical inactivation. We assigned a phase to each spike using the following equation, where t is the spike time, t_L2_ is the L2 protrusion onset of the same trial, and t_L3_ is the L3 protrusion onset:

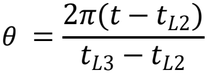

All trial types were included and only trials without five consecutive spout contacts were excluded. We quantified phase locking as the vector strength of the spike phase distribution across trials using the following equation, where θ_k_ is the phase of the kth spike and N the total number of spikes across trials:

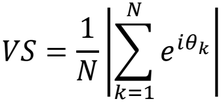

The preferred phase was defined as the angle of the same vector. To examine significance, we circularly shuffled spike phases in each trial by an independent random offset drawn from 0 to 2π 1,000 times. A neuron was determined to be significantly phase-locked if the observed vector strength was greater than the 95th percentile of its permuted null. Neurons with fewer than two trials having spikes during L2-L3 were automatically classified as not phase-locked (n = 4 out of 550 neurons).

##### Classification of signals in single neurons

To quantify mixing (Fig. 2i), we classified each neuron by seven signals, using the criteria of the analyses described above. Lick-phase locking was assigned to neurons with significant vector strength in the L2–L3 cycle (circular shuffle; Fig. 2c). Cue locking was assigned to cue-modulated neurons whose bootstrapped D_L1 − D_cue confidence interval lay above zero (Fig. 2d). Spout-location memory was assigned to neurons with persistent divergence lasting longer than 300 ms after L2 contact (Fig. 2e). Previous trial type was assigned to neurons with significant pre-cue modulation by the previous trial’s spout location (one-way ANOVA; Fig. 2f). 3D contact site, 3D tongue position at contact, and lick number were assigned from the XGBoost encoding models. Each of the three variables was counted as encoded only if removing its predictor family significantly reduced held-out model performance (permutation test, Bonferroni-corrected P < 0.0167; Fig. 2h), so that it explained firing not accounted for by the other predictors. Lick phase, cue, contact and tongue position were classed as sensorimotor signals, whereas spout-location memory, previous trial type and lick number were classed as cognitive signals. We analyzed the number of signals encoded by each neuron and the combinations of signals. Since lick-phase locking may not be independent of contact and tongue position, we additionally repeated this analysis after excluding lick-phase locking. Neurons were included if they were testable in at least one analysis (n = 606); neurons not testable for a given signal were counted as not encoding it.

To ask whether signal mixing was random, we compared the observed number of neurons with a given combination of signals against the null distribution obtained from permuting each variable independently across neurons 10,000 times while preserving the prevalence of each variable across all neurons. Each variable was permuted only among the neurons tested for it. For the dataset without cortical inactivation, we counted neurons encoding each of the 21 pairs of the seven signals, from the same permutations. For the cortical inactivation datasets, we counted neurons encoding all three of contact site, tongue position, and lick number in control and inactivation conditions. Counts expected by chance are the means of the null distribution. P values were two-sided and Bonferroni-corrected for the no-inactivation (P < 0.05/21) and inactivation datasets (P < 0.05/2).

##### Spatial distribution of neurons

We examined whether the distribution of neurons with a specific property (Extended Data Fig. 3a, significant L2 selectivity; Extended Data Fig. 3b, L2 side selectivity; Extended Data Fig. 3c, L2 divergence latency; Extended Data Fig. 3k, sensorimotor and cognitive signals) differed along the anteroposterior anatomical axis. We restricted the analysis to the anteroposterior axis, because it was the axis along which our recordings were most widely distributed (Fig. 1f, g) and much of the variation in mediolateral and dorsoventral position followed from the changing shape of TN along its AP axis.

We computed the probability that a neuron of a given type lay more anterior than a neuron not of that type, which equals the area under the receiver operating characteristic curve (AUC) for separating the two groups of neurons by AP coordinate, using the following equation where U is the Mann–Whitney statistic, n₁ the number of neurons of the specific type, n₀ the number of neurons not of the specific type:

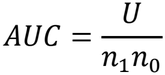

An AUC above 0.5 means that type of neurons lay more anterior and an AUC of 0.5 means no difference along the anteroposterior axis. To examine significance, we randomly permuted labels of neuron types against the AP coordinates 20,000 times and an AUC was significant if it was further away from 0.5 than the 95th percentile of the permuted null. 95% confidence intervals were determined from 10,000 bootstrap resamples of neurons. The displayed prevalence curves in Extended Data Fig. 3a-c, k were Gaussian-weighted local averages (standard deviation 250 µm) of neurons of each type.

##### Single neuron decoding of trial type

Single neuron decoding was used to examine whether and for how long individual neurons carried information about left versus right trial types. We excluded recentering trials and required L1-L5 to all make spout contacts. We also required at least 8 trials on both left and right sides (8 per side × inactivation condition for cortical inactivation). Spikes were counted in 50 ms causal sliding windows with a 10 ms step size. AUC, as described above, was computed as the probability that there were more spikes in a left trial than a right trial. Decoding accuracy was determined as max(AUC, 1 − AUC). To examine significance, we randomly permuted labels of left versus right trial types 1,000 times and a decoding accuracy was significant if it was greater than the 95th percentile of its permuted null.

For computing divergence duration in real time (Fig. 2e), we required three consecutive significant windows to define the onset of persistent divergence, and then three consecutive non-significant windows to define the offset. A neuron was defined to be persistently divergent if the duration, computed as the difference between the defined offset and onset, was greater than 300 ms, approximately the 99th percentile of lick-cycle durations (305 ms).

In analyses of cortical inactivation (Fig. 4b-e, Extended Data Fig. 9b-e), we wanted to rule out temporal misalignment and impairment in tongue-aiming as confounds underlying diminished neural separation between left and right trials. We therefore time-warped each trial piecewise with onsets and offsets of L2-L5 as anchors (Fig. 4b, Extended Data Fig. 9b). The full analysis window extended from L2 onset to 50 ms after L5 offset. We also excluded inactivated trials where the analysis window ended after the end of inactivation (1,000 ms after L1 contact onset). We then subsampled trials to the smaller of the control and inactivated trial numbers for each neuron and repeated 30 times.

In each of the 30 resample runs, significant decoding using neural activity was determined in each bin as described above, for control and inactivated trials separately. We also likewise determined significant decoding of left versus right trials using tongue position angle in bins when the tongue protruded out of the mouth. With these values we computed three measures: 1) the longest duration of persistent divergence (as defined above), as a fraction of windows in the full analysis window; 2) the fraction of windows with significant neural-activity-based decoding in epochs when tongue-position-based decoding was significant; 3) the fraction of windows with significant neural-activity-based decoding in epochs when the tongue was inside the mouth, defined as the gap between the offset of a lick and the onset of the next lick. The three measures were averaged across the 30 resample runs.

The procedure above was repeated 1,000 times with permuted labels of control and inactivated trials. An observed difference was significant if it was lower than the 5th percentile of the shuffle distribution.

##### Population decoding of trial type

Population decoding was used to analyze whether information about trial types (ipsilateral or contralateral trial relative to the recording hemisphere, or whether inactivation occurred or not) existed among all recorded neurons. A minimum of 10 trials per trial type after trial exclusions (see below) was required for a neuron to be included. On each repeat, we randomly split trials within each trial type into a training (70%) set and a test (30%) set and constructed 100 training and 50 test pseudotrials per trial type by sampling with replacement from the training and test sets, respectively. No trial contributed to both sets. Spikes were counted and z-scored by the training set. A linear support vector machine (SVM, hinge loss, L2 regularization, C = 1; MATLAB fitclinear) was trained on the training pseudotrials and evaluated on the test pseudotrials. Balanced decoding accuracy was averaged over 10 repeats with independent splits and draws.

To examine significance, we randomly permuted labels of trial types 1,000 times and repeated the pipeline described above. Mean decoding accuracy in a fixed time window was significant if it was higher than the 95th percentile of its permuted null. The significance dots of each single window in the plots were computed with 100 permutations, and were uncorrected and for display only.

For previous-trial decoding (Fig. 2f, Extended Data Fig. 5b, d, Extended Data Fig. 9h-m), a trial n was included if there was no tongue protrusion (detected from videos and tongue segmentation) in the 1 s pre-cue window and the immediately preceding trial (n-1) had an assigned spout position. Previous-trial type was decoded on trials in which the spout in trial n-1 was displaced laterally and did not recenter. We also decoded the trial type in the current trial (trial n) as a positive control and trial type in the next trial (trial n+1) as a negative control. For Extended Data Fig. 5d, we decoded trial types two trials back (n-2). For all of these, the trials for which the trial type was decoded (n, n+1, or n-2) also had to be lateral and not recentered. The decoding window was 200 ms long with a 50 ms step size. The same split and draws were used for each window in each repeat. Mean decoding accuracy in the 1 s pre-cue window and its significance were reported. For the cortical inactivation dataset, control and laser trials were defined based on trial n-1.

To test whether decoding accuracy depended on the intertrial interval (ITI, Fig. 2f), decoding accuracies from trials in the shortest and longest quartiles of ITI were compared and the difference was tested against a null obtained from 1,000 permutations of quartile labels within each session and trial type. The 95% CI was computed from 1,000 bootstrap resamples of neurons. We also compared pre-cue decoding of previous trial type in the no-inactivation dataset and control trials in the cortical inactivation dataset (Extended Data Fig. 9k). Each mouse was treated as the unit of replication, as the two datasets did not share mice. Thirty neurons (the number in the mouse with the fewest neurons) were randomly drawn from each mouse, each contributing 20 trials per trial type. The neuron draws were repeated 20 times and the mean decoding accuracy of the previous trial type in the 1 s pre-cue window (as described above) was averaged. The observed mean difference between the two datasets was compared with those computed from all 56 possible permutations of mouse label (5 mice in the no-inactivation dataset, and 3 in the cortical inactivation dataset). The smallest possible one-sided P was 1/56 = 0.018, which was what we observed. The same comparison was performed with current trial and next trial decoding as controls.

For decoding accuracy aligned to L2 protrusion onset during cortical inactivation (Fig. 3i, Extended Data Fig. 8q), the decoding window was 50 ms long with a 20 ms step size. We subsampled trials to the smaller of the control and inactivated trial numbers for each neuron and trial type, and repeated 10 times. Decoding accuracy and permuted null were averaged across the 10 repetitions. Decoding accuracy between control and inactivated trials over 6 non-overlapping windows from 0 to 300 ms after L2 onset was compared and the difference was tested one-sided against a null obtained from 1,000 permutations of control and inactivation labels within each neuron and trial type.

##### Population decoding of lick number

Population decoding also was used to analyze whether lick number encoding was disrupted with cortical inactivation (Fig. 4h, Extended Data Fig. 10c). We included only center, non-recentering trials where L1-L5 all contacted the spout. For inactivation trials, L5 was required to complete within 1 s of the first contact. Neurons with a minimum of 5 trials per control or inactivated condition were included. Spikes were counted in a fixed ±60 ms window around each lick’s contact onset. Only L2-L5 were analyzed as L1 was only partially covered by inactivation.

On each repeat, we randomly split trials in each session and condition (control and inactivation) into halves (training and test sets). For each neuron, the 4 condition × half groups were subsampled to the smallest of the 4 trial numbers. We constructed 400 training and 200 test pseudotrials per group by sampling trials with replacement. Each trial contributed all four licks (L2-L5). Training and test sets were drawn from the two halves of each condition so no trial contributed to both sets. A multinomial logistic regression with L2 regularization (softmax objective as in scikit-learn LogisticRegression, C = 0.01, implemented in MATLAB) was trained on the training set of one condition and evaluated on the test set of the same condition and the other condition in turn, giving rise to within- and cross-condition decoding accuracies. Decoding accuracy was averaged over 50 repeats with independent splits and draws. Differences in decoding accuracies were tested two-sided against a null obtained from 1,000 permutations of control and inactivation labels.

##### PCA of TN population activity

We examined divergence of TN population activity across trial types by using PCA to reduce the dimensionality of our data similar to previous studies^9,32^ (Extended Data Fig. 5a,c, Extended Data Fig. 9f,g, Extended Data Fig. 10d-i). Neurons with a minimum of 5 trials per condition were included. Spike times of neurons were binned (20 ms, whole-trial analyses; 10 ms, lick-aligned analyses) and converted into firing rates. The firing rates of each neuron were soft-normalized by their standard deviation (at least 1 spike/s) across all trials and bins, averaged within each condition, and smoothed with a causal boxcar filter. PCA was run on the rate histograms mean-centered across conditions (a matrix of neurons × timebins × conditions). Condition-averaged responses were projected onto the top k principal components together explaining >90% of the variance. The neural distance was computed as the Euclidean distance in these k dimensions. Neural trajectories were plotted in the top three dimensions. A neural distance was significant if it was greater than the 97.5th percentile of a null distribution obtained from permuting condition labels.

For analyzing pre-cue divergence based on previous spout location (Extended Data Fig. 5c), a trial was included if there was no tongue protrusion in the 1 s pre-cue window, the immediately preceding trial (n-1) had an assigned spout position and it was not recentered. Spike times were aligned to cue onset and converted into firing rates from −1,900 to 1,000 ms in 20 ms bins smoothed with a 120 ms causal filter. Similarly, we analyzed divergence from −1,900 to 3,900 ms relative to the cue in non-recentering trials of the same neurons (Extended Data Fig. 5a).

For analyzing the cortical inactivation dataset (Extended Data Fig. 9f,g), we divided lateral, non-recentering trials into four conditions: control ipsilateral, control contralateral, laser ipsilateral and laser contralateral. Spike times were aligned to L2 protrusion onset and converted into firing rate from −290 to 300 ms in 10 ms bins smoothed with a 60 ms causal filter. A single PCA was run on all four conditions. The averaged difference between the control and inactivated neural distances over 0-300 ms after L2 onset was computed and tested two-sided against a null distribution obtained from permuting control versus inactivation labels.

For analyzing lick sequence geometry under cortical inactivation (Extended Data Fig. 10d-i), we analyzed L1-L5 in center, non-recentering trials. Inactivated trials were required to have L5 completed within 1 s of the first contact. For each lick, spike times were aligned to contact onset and converted into firing rate from −60 to 60 ms in 10 ms bins smoothed with a 30 ms causal filter. A single PCA was run on all licks in both control and inactivated conditions. The position of each lick was defined as its projection onto the first 15 (TJM1) or 18 (TJS1) dimensions, averaged across time bins in the analysis window. Euclidean distance between the positions of every pair of licks was computed (Extended Data Fig. 10e, h). Additionally, to quantify the direction of the lick sequence, the cosine distance between the odd control and laser trial displacement vectors for every pair of licks from L2-L5 was computed (Extended Data Fig. 10f,i). The same computation was repeated between odd and even control trials as a reference. For comparing Euclidean and cosine distances between control and inactivated conditions, the observed value was tested two-sided against a null distribution obtained from permuting control versus inactivation labels 1,000 times.

##### Single-neuron encoding models

Single-neuron encoding models were used to quantify how much different variables uniquely contributed to activity of individual neurons, given that many of them covary to some extent (Fig. 2h, Extended Data Fig. 6). We predicted the numbers of spikes in a fixed 100 ms window after each contact onset of L1-L5 (5 observations per trial), using 3D coordinates of the contact sites, 3D coordinates of tongue tip position at the moment of contact, other lick kinematics (protrusion duration, contact duration, CSM duration, number of acceleration peaks, path length, peak speed), lick number, and trial number within the session to account for drifts.

We modelled spike counts as Poisson variables with two methods, with the same neurons, observations and cross-validation folds. The first was a nonlinear model, gradient-boosted regression trees^42–44^ (XGBoost 3.2.0; objective count:poisson, 100 boosting rounds, maximum depth 3, learning rate 0.1, row subsampling 0.4, minimum child weight 10, L2 penalty 5). To compare nonlinear and linear contribution of different predictors, the second method was a Poisson generalised linear model with an exponential link^9^ (MATLAB glmfit). Lick number was entered as four Booleans (L1 = 0000, L2 = 1000, L3 = 0100, etc.). Protrusion and contact durations, pathlength, and peak speed were log-transformed.

We randomly assigned trials to five cross-validation folds. Every lick of a trial was in the same fold so that no trial contributed to both the training and test sets. Held-out Poisson deviance, 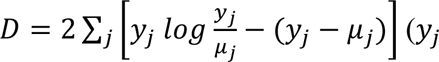 is the observed spike count in the jth window and *μ_j_* the spike count predicted by the model), was summed across folds, and overall goodness-of-fit was expressed as 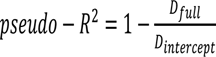, the intercept model predicting the training-set mean.

The unique contribution of a predictor group was computed using the following equation, where D_reduced,i_ is the held-out deviance of the model refitted after removing the ith predictor group:

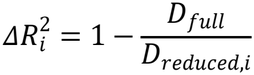

Note that because the denominator is the reduced model rather than the intercept model, ΔR² measures the contribution of the removed predictor(s) that cannot be absorbed by all other predictors. It is therefore a conservative estimate of how much a predictor contributes to the spikes of a neuron since some predictors covary.

To examine the significance of unique contributions of a predictor, we performed permutations by replacing values of the predictor in a trial across all L1-L5 with values from another trial, randomly drawn without replacement. For lick number, we permuted it within each trial instead. For each permutation, the full and the reduced model were fitted on the same permuted values. The one-sided P was computed by comparing the observed unique contributions against the permuted null obtained from 250 permutations. We tested three predictor groups (contact, tongue position, and lick number) and used a Bonferroni-corrected threshold of P < 0.05/3 = 0.0167. Full GLM of 13 out of 550 neurons performed worse than −100% pseudo-R² (the divergent models) and those neurons were excluded from comparisons between XGBoost and GLM.

For the cortical inactivation experiments, we only applied XGBoost as the focus here was to capture the complete contribution of predictors instead of comparing nonlinear and linear contributions. Two approaches were taken. First, XGBoost was fitted to all trials of a neuron and inactivation state was entered as a binary predictor. The unique contribution of inactivation state was also computed (Extended Data Fig. 8i-k). Second, XGBoost was fitted to control and inactivated trials of the same neurons separately (Extended Data Fig. 10j-n). The control trial numbers were subsampled, once, to match the trial numbers of the inactivated condition. Unique contributions of each predictor between the two conditions were compared with a two-sided paired Wilcoxon signed-rank test (Bonferroni-corrected threshold of P < 0.05/3 = 0.0167).

##### Statistics

*T*-tests, Wilcoxon rank-sum, ANOVA, and Fisher’s exact tests were implemented with the built-in functions of MATLAB. Hierarchical bootstrap tests were performed by resampling mice (or sessions) and then trials within conditions, both with replacement. The measure of interest (for example, median) was computed on each round of bootstrapping. Permutation tests were performed by shuffling labels of the condition of interest or permuting the variable of interest while holding other variables fixed. The observed value was compared against the permuted null distribution.

##### Use of AI tools

A large language model (Claude, Anthropic) was used as an assistant during analysis and manuscript preparation. For the analyses, the model drafted MATLAB and Python analysis code, proposed statistical tests and controls, and summarised analysis outputs. For the manuscript, it assisted with drafting and editing text. All analytical decisions, statistical choices, interpretations and conclusions were made by the authors. The authors reviewed, verified and revised all code and text, and take full responsibility for the content of this article. No data, results or citations were generated by AI.

## Data Availability Statement

Data will be made available on DANDI/Zenodo upon publication. Source data are provided with this paper.

## Code Availability Statement

Custom MATLAB and Python code used for analysis will be available on GitHub here: https://github.com/GoldbergLab

## Acknowledgements

We thank Cornell Institute of Biotechnology’s BRC for Zeiss LSM 710 and LSM 980 confocal use. We thank Weiwei Chen for code used to denoise electrophysiology data. We thank Teja Bollu, Brendan Ito, Antonio Fernandez-Ruiz, Nilay Yapici, John Krakauer, and Goldberg lab members for helpful discussions. We thank Teja Bollu, Brendan Ito, and Goldberg lab members for comments on the manuscript.

## Author Contributions

Y.G. and J.H.G. designed the experiments. Y.G., A.E.G., and L.K. conducted all experiments and trained all animals. Y.G. analyzed all data. B.M.K. and Y.G. built both the hardware and software necessary for data acquisition. Y.G. and J.H.G. wrote the manuscript. This work was supported by funding to J.H.G. from the National Institute of Neurological Disorders and Stroke of the National Institutes of Health under award number R01NS138093.

## Supplemental Information

Supplementary Tables 1–8. Supplementary Video.

## Extended Data Figures

**Extended Data Fig. 1.**
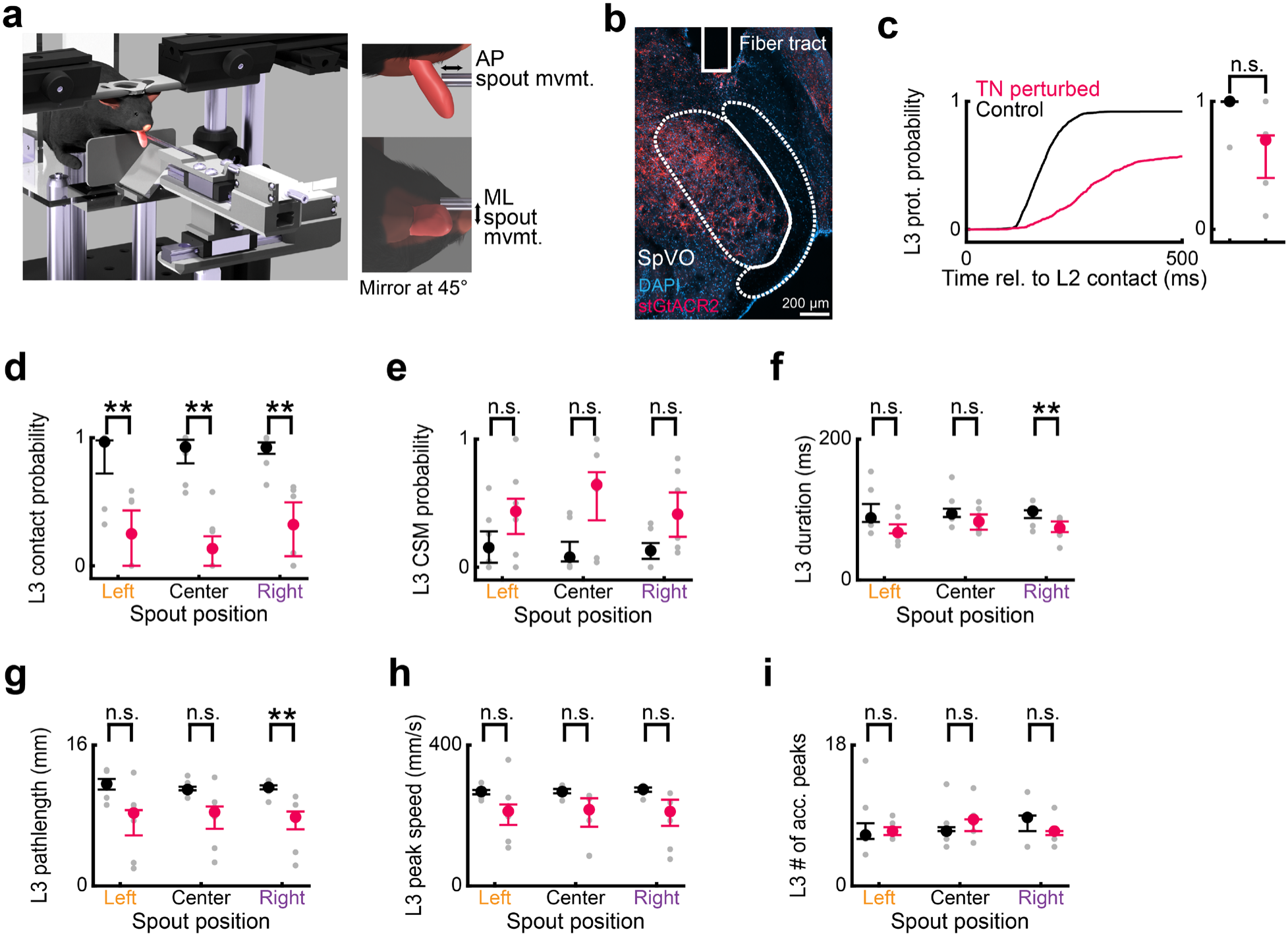
Trigeminal nucleus (TN) perturbation impairs re-aiming and spout contact but leaves other lick kinematics largely intact. **a,** Setup in 3D (left) and 2D (right) schematics. Head-fixed mice licked a water spout movable along the anteroposterior (AP) and mediolateral (ML) axes. **b,** Histological verification of Cre-dependent expression of stGtACR2 (red) in the brainstem of a Vgat-cre mouse (cyan, DAPI). The 200-μm-diameter fiber tract (traced with solid white lines) was over the spinal trigeminal nucleus pars oralis (traced with white dotted lines). Scale bar, 200 μm. **c,** Cumulative third-lick (L3) protrusion (prot.) probability after the second lick (L2) contact for control (black) and TN-perturbed (pink) trials across mice (left). Right, L3 prot. probability in the 500 ms after L2 contact. **d–i,** L3 contact probability (**d**), corrective submovement (CSM) probability (**e**), duration (**f**), path length (**g**), peak speed (**h**) and number of acceleration peaks (**i**). n = 6 mice (n = 5 in **c**: in one mouse, perturbation ended 250 ms after L2 contact instead of 500 ms; **d–i** only examined L3 during perturbation). For **c–i**, median ± IQR. Gray dots, individual mice. Two-sided bootstrap tests, Bonferroni corrected. **P < 0.01; n.s., not significant. Exact statistics in Supplementary Table 1.

**Extended Data Fig. 2.**
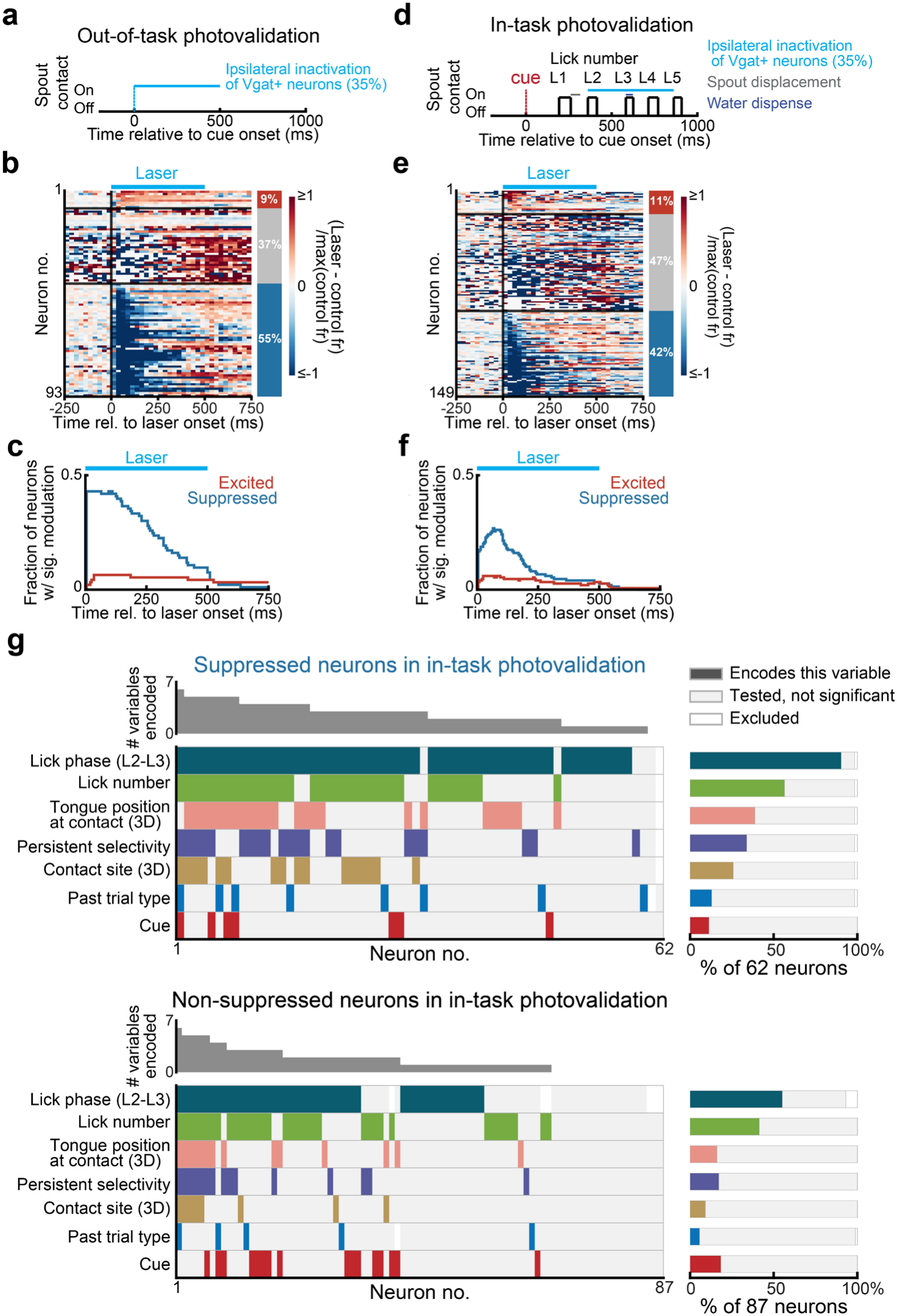
Electrophysiological validation of the optogenetic perturbation of the trigeminal nucleus (TN). **a,** Schematic of out-of-task photovalidation. **b,** Heatmap of TN neurons recorded during out-of-task inactivation (n = 93 single neurons, 2 mice, 16 sessions). Grouped by neurons with significant excitation (red, n = 8), significant suppression (blue, n = 51), or no significant modulation (gray, n = 34) within 100 ms after laser onset. Two-sample t-test. Sorted by maximum depth of inactivation modulation, defined as the firing rate (FR) difference between laser and control trials in each window normalized by the maximum firing rate in control trials. Color map capped at ±1. **c,** Fraction of neurons excited or suppressed at time windows relative to laser onset. **d-f,** Same as **a**-**c** but for in-task photovalidation in the same mice and sessions. n = 149 total neurons. Significant excitation, n = 17; significant suppression, n = 62; no significant modulation, n = 70. **g,** Barcode plot of variables encoded by neurons suppressed (top) and not suppressed (bottom, excited or not modulated) during in-task photovalidation. Neurons sorted by number of variables encoded; variables sorted by prevalence (right). Variables encoded defined in the same way as in Fig. 2i.

**Extended Data Fig. 3.**
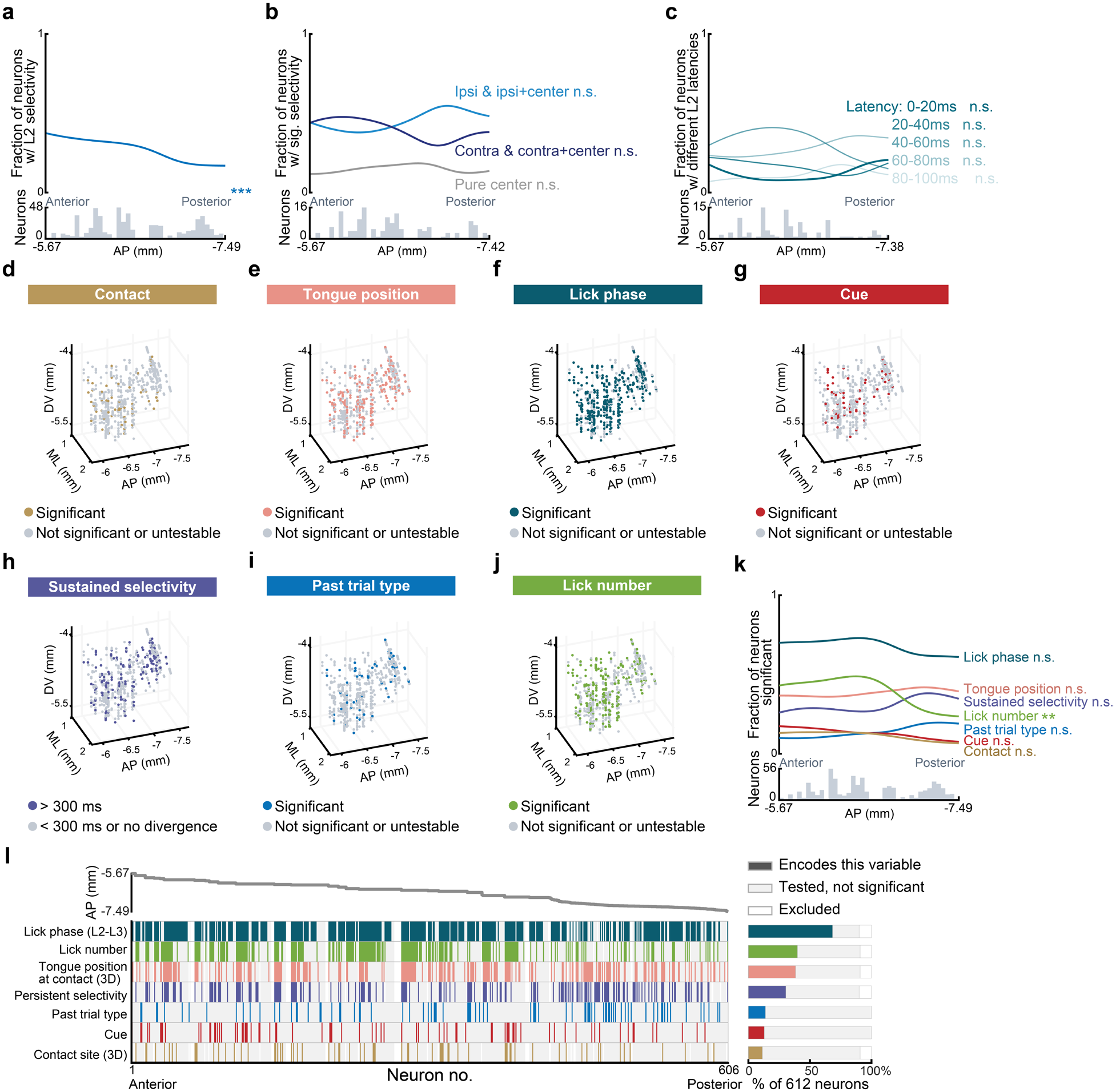
Spatial distribution of sensorimotor and cognitive signals throughout the trigeminal nucleus. **a–c,** Top, fraction of neurons (Gaussian-weighted local average) with significant second lick (L2) selectivity (**a**, see Fig. 1g), different side selectivity (**b**, see Fig. 1j), and L2 divergence latencies (**c**, see Fig. 1k) along the anteroposterior (AP) axis of the trigeminal nucleus. Bottom, number of neurons analyzed at distinct AP coordinates. **d–j,** Spatial distributions (ML, mediolateral; DV, dorsoventral) of neurons with contact-site-encoding (**d**, brown, see Fig. 2a), tongue-position-encoding (**e**, pink, see Fig. 2b), lick-phase-locking (**f**, dark teal, see Fig. 2c), cue-locking (**g**, red, see Fig. 2d), persistent selectivity (**h**, purple, see Fig. 2e), previous-trial-type preference (**i**, blue, see Fig. 2f), and lick-number-encoding (**j**, green, see Fig. 2g). **k,** Fraction of neurons with each of the signals from **d–j** (top), and number of neurons at distinct AP coordinates (bottom). **l,** Barcode plot of variables encoded by every TN neuron (n = 606 neurons, as defined in Fig. 2i). Neurons sorted by AP coordinates (top); variables sorted by prevalence (right). For plots of spatial distribution, recordings from the two hemispheres are mapped to the same space. **a–c, k,** Area under the receiver operating characteristic curve (AUC). Bonferroni corrected. n.s., not significant; *P < 0.05; **P < 0.01. Exact statistics in Supplementary Table 3.

**Extended Data Fig. 4.**
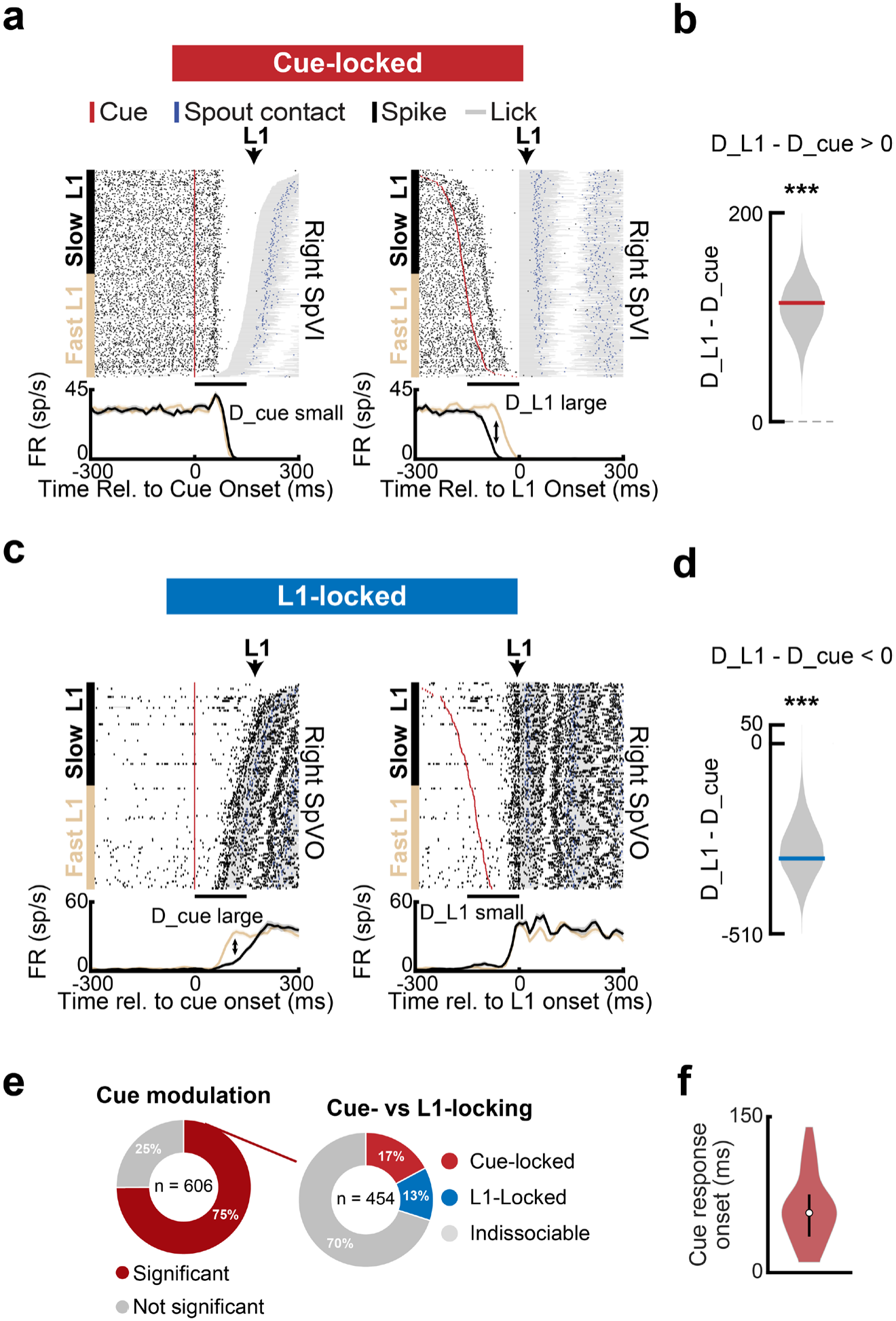
Activity of trigeminal nucleus (TN) neurons after the cue can be cue- or first-lick (L1)-locked. **a,** Rasters (top) and rate histograms (bottom) of an example cue-locked neuron aligned to cue onset (left) and L1 onset (right). Rasters are grouped by L1 latency after the cue (gold, fast L1 with shorter latency, median-split; black, slow L1 with longer latency, median-split). D_cue/D_L1, metric describing the rate histogram distance between fast and slow L1 trials when cue-/L1-onset-aligned. Shading, bootstrapped s.e.m. Black line, 150 ms windows for rate histogram distance calculations. FR, firing rate. SpVI, spinal trigeminal nucleus pars interpolaris. **b,** Bootstrapped D_L1 − D_cue distribution for the example neuron in **a** (red line, observed value 114; 95% CI [63, 155]; two-sided bootstrap test, P < 0.0002). **c, d,** Same as **a**, **b** but for an example L1-locked neuron (**d**, blue line, observed value −308; 95% CI [−414, −132]; two-sided bootstrap test, P = 0.0006). **e,** Percentage of neurons with significant cue modulation (left, dark red, n = 454, paired t-test between firing rate 150 ms before the cue versus 150 ms after the cue) and without (gray, n = 152), and percentage of the cue-modulated neurons that are cue-locked (n = 78, bootstrapped D_L1 − D_cue > 0), L1-locked (n = 58, bootstrapped D_L1 − D_cue < 0) or indissociable (n = 318, D_L1 − D_cue not significantly different from 0). ***P < 0.001. Direction of significant cue modulation in **e** defines cue-excitation and cue-suppression in cue-locked neurons (see Fig. 2d). **f,** Onset latency of cue response of cue-locked neurons. White dot, median, 57.5 ms; vertical black bar, IQR, [35, 75].

**Extended Data Fig. 5.**
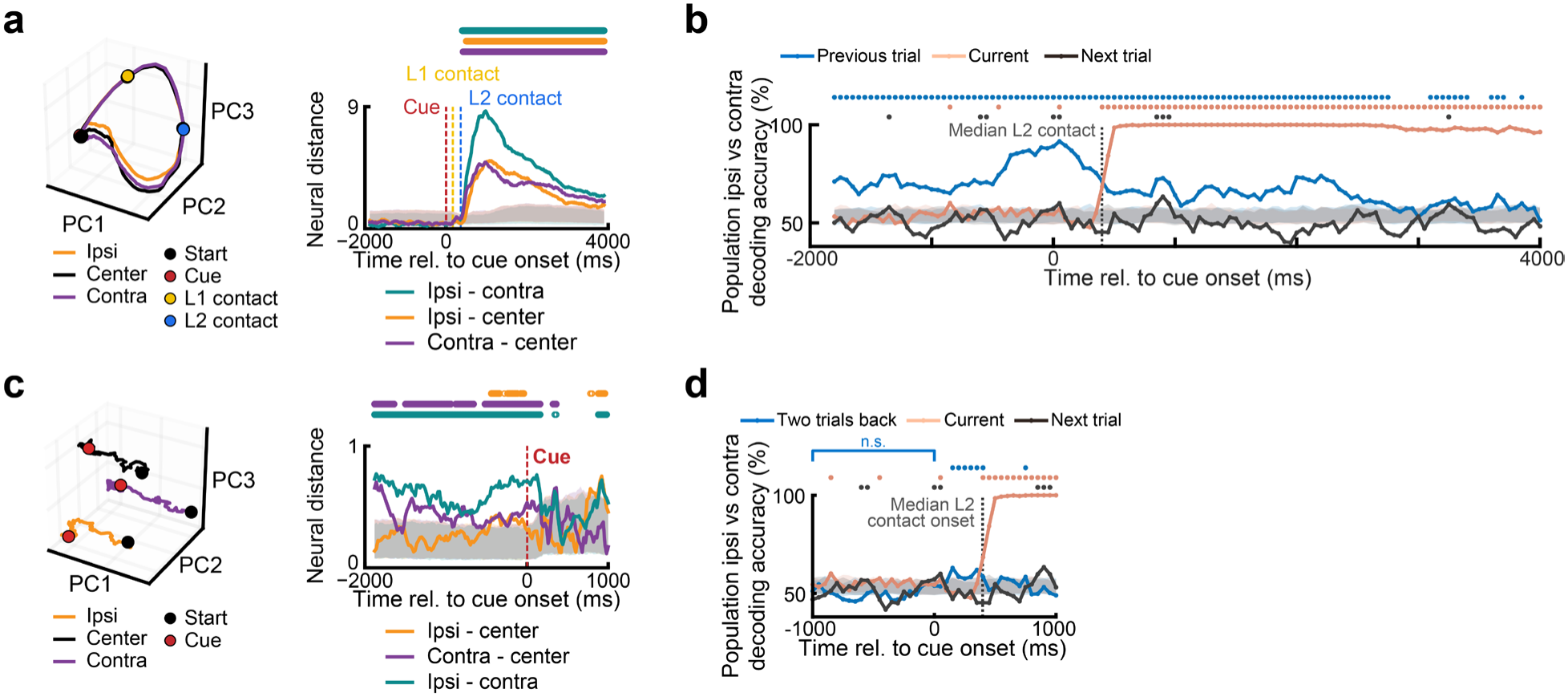
Persistent divergence in the neural population activity space carries a memory of spout location. **a,** Left, first three principal components (PCs) of population activity from −1900 ms to 3900 ms relative to the cue, condition-averaged based on whether the spout was ipsilateral (ipsi), center, or contralateral (contra) in the current trial. Right, Euclidean neural distance between each pair of conditions, projected onto the top 9 PCs (>90% of variance). PCA fitted on the same window. Dashed lines, cue and median L1 and L2 contact. **b,** Accuracy of decoding (support vector machine) from neural population activity whether the spout position was ipsi versus contra relative to the recording side, in the previous trial (blue). Decoding accuracy of spout location in the current (peach) and next trial (black) are shown as positive and negative controls respectively. Dotted black line, median L2 contact onset. Same as Fig. 2f but extending from 2000 ms before the cue (red vertical line) to 4000 ms after the cue. **c,** Left, first three PCs of population activity from −1900 ms to 50 ms relative to the cue, condition-averaged based on whether the spout was ipsi, center, or contra in the previous trial. Right, Euclidean neural distance between each pair of conditions, projected onto the top 4 PCs (>90% of variance). PCA fitted on −1900 ms to 1000 ms relative to the cue. **d,** Same as **b** but blue is accuracy of decoding spout location two trials back and time range spans −1 s to 1 s relative to the cue. Current and next trial decoding replotted from Fig. 2f. Blue bracket, 1 s pre-cue window tested against the null. P = 0.5175. n.s., not significant.

**Extended Data Fig. 6.**
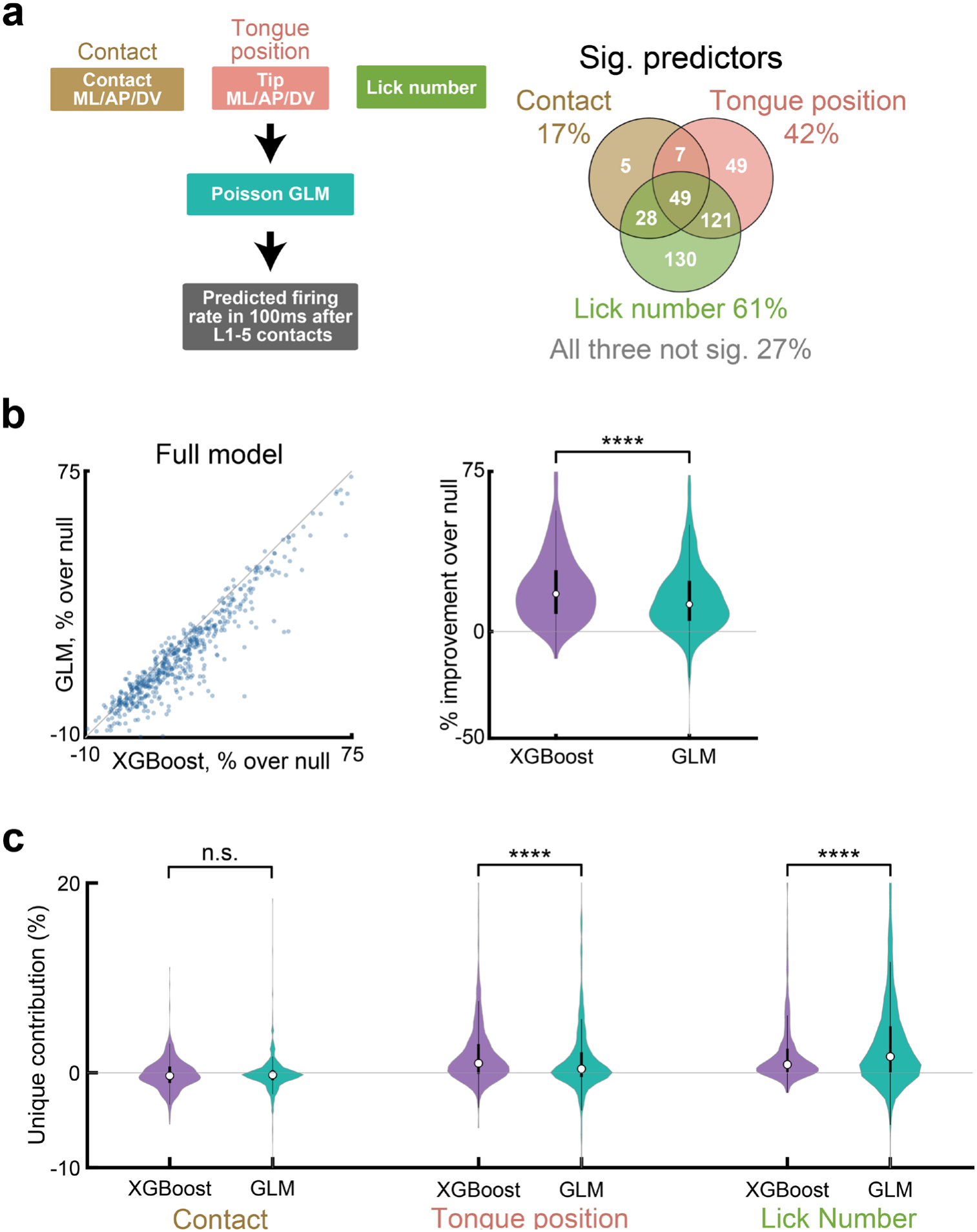
Encoding models reveal unique contributions of contact, tongue position, and lick number to activity of trigeminal nucleus (TN) neurons. **a,** Poisson GLM predicting firing rate in the 100 ms after contact of each lick, from the first lick (L1) to the fifth lick (L5). Three families of predictors were used: contact (brown) as the mediolateral (ML), anteroposterior (AP), and dorsoventral (DV) coordinates of the contact centroid, tongue position (pink) as the ML, AP, and DV coordinates of the tongue tip at onset of contact, and lick number (green). Right, number of neurons with each predictor family as a significant predictor (one-sided permutation tests; Methods). **b,** Scatter plot (left) and violin plot (right) showing full model performance as percentage improvement over the intercept-only null model. XGBoost, purple, same as Fig. 2h, 17.65%, IQR [8.32, 28.58]; GLM, teal, 12.76%, [5.14, 23.65]; P = 8.55E-60. **c,** Violin plot (white dot, median; vertical black bar, IQR) showing unique contribution by contact, tongue position, and lick number for XGBoost versus GLM. Unique contribution is defined as full model performance over the partial model without that predictor family. Contact: XGBoost, -0.31%, IQR [-1.05, 0.63]; GLM, -0.23%, [-0.74, 0.27]; *P* = 0.541. Tongue position: XGBoost, 1.01%, IQR [-0.07, 2.99]; GLM, 0.42%, [-0.42, 2.12]; *P* = 3.82E-12. Lick number: XGBoost, 0.87%, IQR [0.11, 2.51]; GLM, 1.71%, [0.07, 4.87]; *P* = 3.09E-20. n = 550 neurons were analyzed in both models but 13, 14, 13, and 15 neurons were excluded from the four pairs of comparisons in **b** and **c** because GLM did not converge. **b, c,** two-sided Wilcoxon signed-rank; uncorrected *P* listed. n.s., not significant; ***P < 0.001; Bonferroni corrected in **c** (× 3).

**Extended Data Fig. 7.**
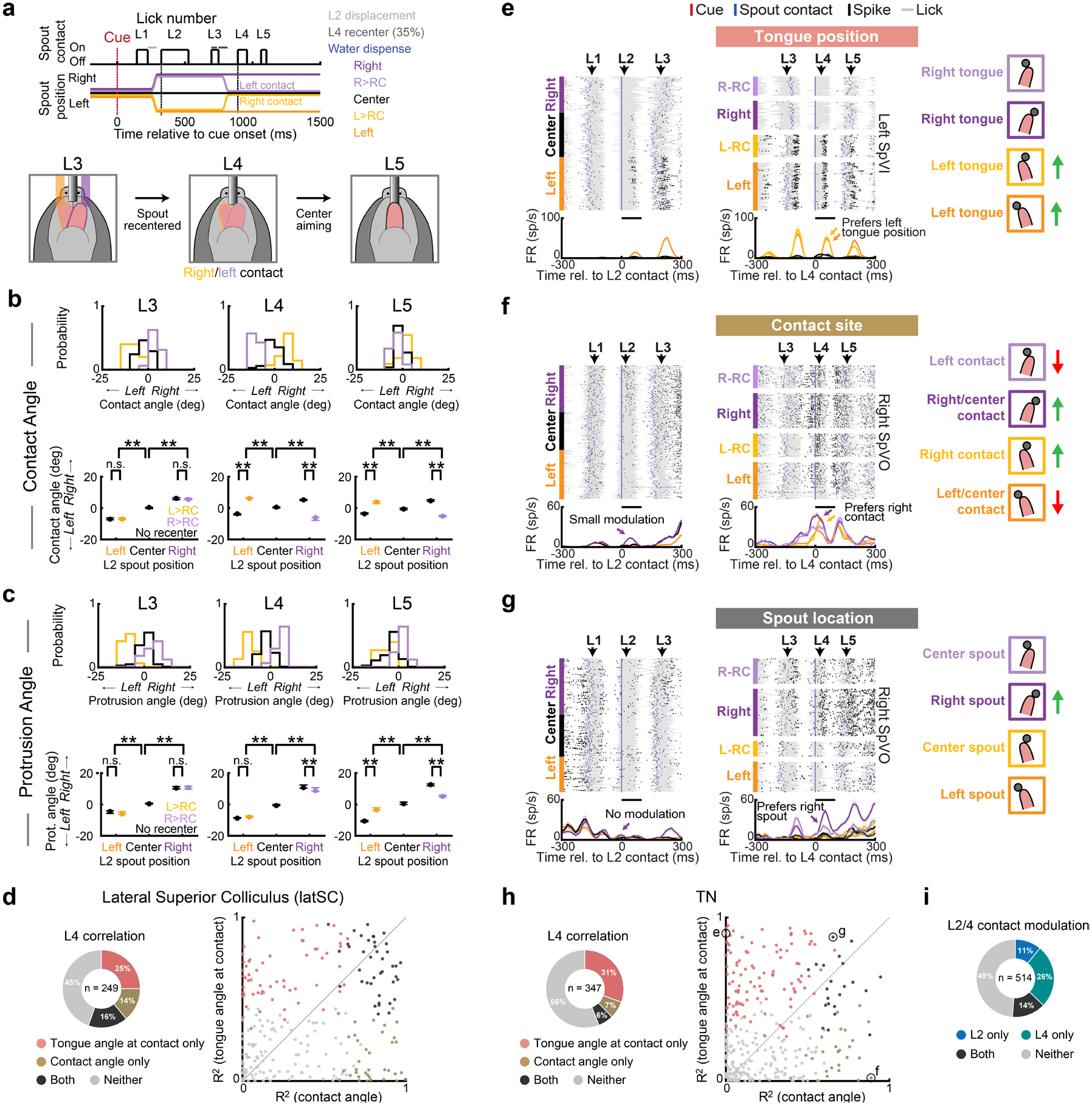
Trigeminal nucleus (TN) neurons encode tongue position, contact, and spout location. **a,** Trial structure. The spout was recentered (35% of trials) from left (left recentering, L>RC, yellow) or right (right recentering, R>RC, light purple) positions after the third lick (L3) to induce right or left contacts on the tongue in the fourth lick (L4). Alternatively, the spout stayed left (left non-recentering, orange), center (black), or right (right non-recentering, purple) after the second lick (L2) displacement, as in Fig. 1a. **b,** L3–L5 contact angles in an example session (top) and across all recording sessions (bottom, n = 47 sessions from 5 mice). Median ± IQR. Two-sided bootstrap tests, Bonferroni corrected. **P < 0.01; n.s., not significant. **c,** Same as **b** but for L3–L5 protrusion angles. **d,** Percentage of lateral superior colliculus (latSC) neurons (left) with L4 activity (100 ms window aligned to contact onset) significantly correlated with tongue angle at contact only (pink, n = 62), contact angle only (brown, n = 35), both (black, n = 41), and neither (gray, n = 111). Right, R^2^ values of the same neurons. Data from Ito et al. 2025, n = 249 neurons, 4 sessions, 4 mice. **e–g,** Rasters and rate histograms of example TN neurons encoding tongue position (**e**), contact (**f**), and spout location (**g**), aligned to L2 contact onset (left) or L4 contact onset (center). Shading, bootstrapped s.e.m. Black line, 100 ms window for L2 or L4 modulation. FR, firing rate. SpVO/SpVI, spinal trigeminal nucleus pars oralis/interpolaris. Right, schematics showing the combinations of the three variables on L4 of each trial type. Green arrow, higher firing rate; red arrow, lower firing rate. **h,** Same as **d** but for TN neurons. Tongue angle at contact only, n = 106; contact angle only, n = 25; both, n = 22; neither, n = 194. Example neurons in **e–g** are circled. **i,** Percentage of TN neurons significantly modulated on L2 only (blue, n = 56), L4 only (green, n = 135), both (n = 72), or neither (gray, n = 251). Exact statistics (**b**, **c**) in Supplementary Tables 4 and 5.

**Extended Data Fig. 8.**
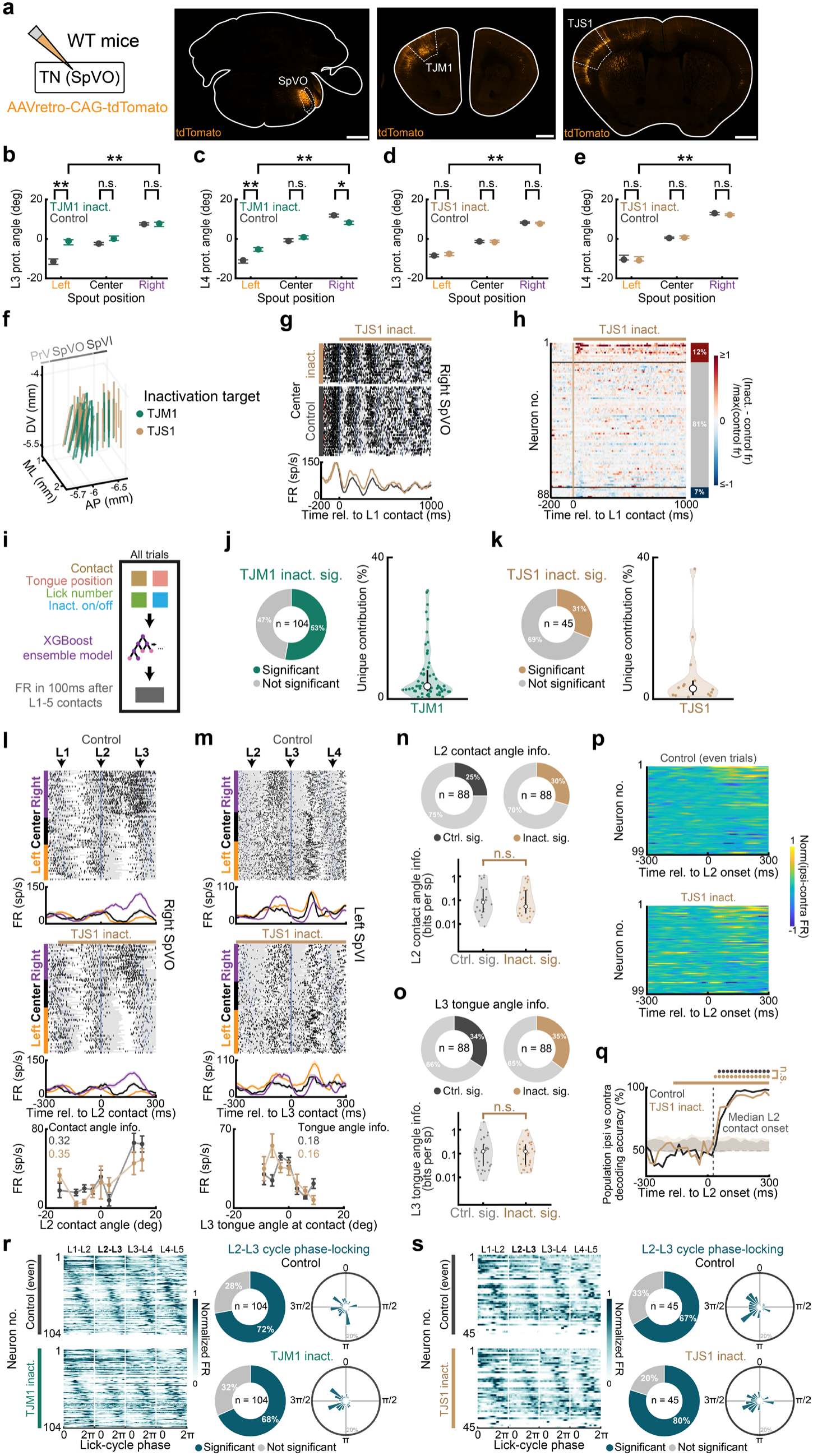
TJM1, but not TJS1, inactivation diminishes sensorimotor signals in the trigeminal nucleus (TN). **a,** Left to right: schematic of unilateral retrograde tracing from the spinal trigeminal nucleus pars oralis (SpVO), local expression in SpVO, cell bodies in TJM1, and cell bodies in TJS1. Labeled cells, orange. n = 2 mice. Scale bar, 1 mm. **b, c,** Third-lick (L3, **b**) and fourth-lick (L4, **c**) protrusion (prot.) angle in control (gray) and TJM1-inactivated trials (dark green). n = 18 sessions across 3 mice. Median ± IQR. Two-sided bootstrap tests, Bonferroni corrected. Top bracket, left vs right trials under TJM1 inactivation. **d, e,** Same as **b**, **c**, but with TJS1-inactivated trials (tan). n = 11 sessions across 2 mice. **f,** Probe tracks in anatomical space for sessions under TJM1 inactivation (dark green) or TJS1 inactivation (tan; 2 shanks per session). AP, anteroposterior; ML, mediolateral; DV, dorsoventral. PrV, principal sensory nucleus; SpVI, spinal trigeminal nucleus pars interpolaris. Recordings from the two hemispheres are mapped to the same space. **g, h,** Same as Fig. 3b, c but for the TJS1-inactivated dataset. In **h**, n = 88 well-isolated neurons, 2 mice, 13 sessions. Excited neurons, dark red, n = 11; suppressed neurons, dark blue, n = 6; not modulated, gray, n = 71. **i,** XGBoost ensemble model predicting firing rate in the 100 ms after contact of each lick, same as Fig. 2h but with inactivation state as an additional predictor. **j,** Percentage (left, n = 55) and unique contribution (right, median 3.60%, IQR [2.20, 8.11]) of neurons with TJM1 inactivation as a significant predictor (dark green). Unique contribution is defined as full model performance over the partial model without the inactivation predictor. White dot, median; vertical black bar, IQR. **k,** Same as **j** but for TJS1 inactivation. n = 14 significant neurons (tan). Median unique contribution 2.96%, [1.15, 5.19]. **l-q,** Same as Fig. 3d-i but for the TJS1-inactivated dataset. **n,** Significant in control trials, n = 22, 0.0843, [0.0334, 0.3024]; significant in TJS1-inactivated trials, n = 26, 0.0561, [0.0290, 0.2664]. P = 0.7800. **o,** Significant in control trials, n = 30, 0.1281, [0.0308, 0.2501]; significant in TJS1-inactivated trials, n = 31, 0.1260, [0.0344, 0.2492]. P = 0.9942. **q,** n = 79 including multiunits (Methods). P = 0.1578. **r,** Left, heatmap showing normalized firing rate (FR) in control (top) and TJM1-inactivated (bottom) trials across all trial types. Each lick cycle (onset to onset) is mapped to 0 to 2π. Both heatmaps are sorted based on odd control trials by preferred lick phase in the L2–L3 cycle, the first full lick cycle after the onset of inactivation. Percentage (center) and preferred phase (right) of neurons with significant L2–L3 phase locking (dark teal, circular shuffle, Methods) in control trials (top, n = 75) and TJM1-inactivated trials (bottom, n = 71). **s,** Same as **r** but with TJS1-inactivated trials (tan). n = 30 (control) and 36 (TJS1-inactivated) neurons with significant L2-L3 phase locking. **b–e,** Exact statistics in Supplementary Table 6. n.s., not significant; *P < 0.05; **P < 0.01.

**Extended Data Fig. 9.**
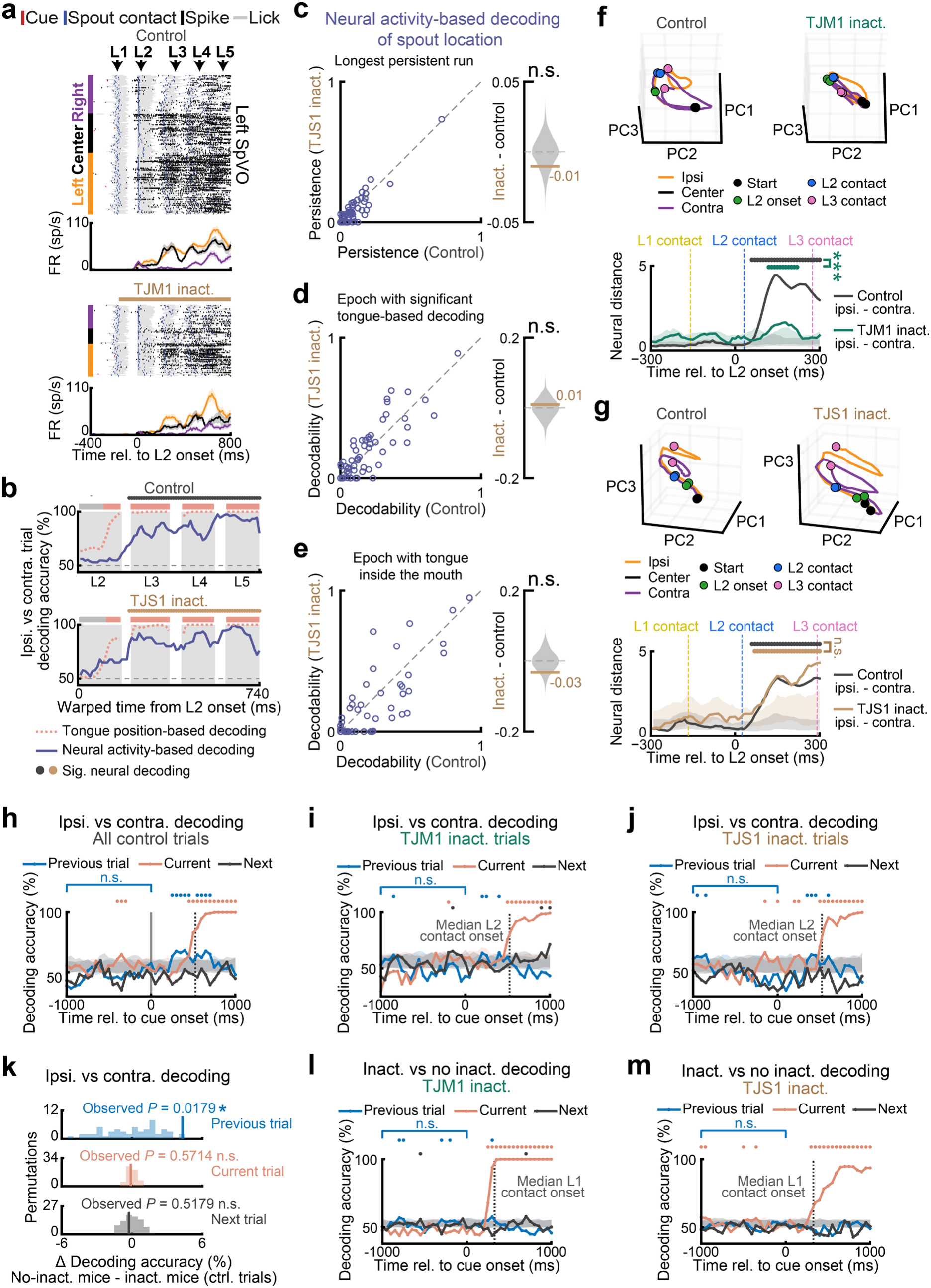
TJM1, but not TJS1, inactivation disrupts within-trial persistent spout location signals in the trigeminal nucleus (TN). **a–e,** Same as Fig. 4a–e but for the TJS1-inactivated dataset. n = 54 neurons. **c,** P = 0.1748; **d,** P = 0.6494; **e,** P = 0.1149. **f,** First three principal components (PCs) of population activity from −50 ms to 300 ms relative to second lick (L2) onset in control (top left) and TJM1-inactivated (top right) trials. Bottom, Euclidean neural distance between ipsilateral (ipsi) and contralateral (contra) conditions, projected onto the top 11 PCs (>90% of variance). Gray, control trials; dark green, TJM1-inactivated (TJM1 inact.) trials. PCA fitted jointly on control and inactivated trials from −290 ms to 300 ms relative to L2 onset. Green bracket compares average ipsilateral–contralateral neural distance in the 300 ms after L2 onset between control and inactivated trials. n = 121 units, 17 sessions. Two-sided permutation test; P < 0.001. **g,** Same as **f** but with the TJS1-inactivated dataset. Top 13 PCs. n = 100 units, 13 sessions. P = 0.6673. **h–j,** Accuracy of decoding (support vector machine) from neural population activity whether the spout position was ipsilateral (ipsi) versus contralateral (contra) relative to the recording side in the previous trial (blue). Decoding accuracy of spout location in the current (peach) and next trial (black) are shown as positive and negative controls respectively. Blue bracket indicates the 1 s pre-cue window where the average decoding accuracy was tested against the permuted null. **h,** Decoding using all control trials in the TJM1- and TJS1-inactivated datasets (P = 0.7612). **i,** TJM1-inactivated trials (P = 0.5624). **j,** TJS1-inactivated trials (P = 0.4126). **k,** Observed difference (vertical lines) in pre-cue ipsilateral versus contralateral decoding accuracy between mice without inactivation (n = 5 mice) and mice with TJM1/TJS1 inactivation (n = 3 mice). Current and next trial decoding shown as negative controls. One-sided P against the null (histograms) computed by randomly assigning mouse identity (56 total combinations). **l, m,** Similar to **i**, **j**, but for decoding whether the trial was an inactivated or non-inactivated trial. **l,** P = 0.0949. **m,** P = 0.2078. For **f–j**, **l**, **m**, dots above indicate significance in each window against the permuted null (shading). n.s., not significant; ***P < 0.001.

**Extended Data Fig. 10.**
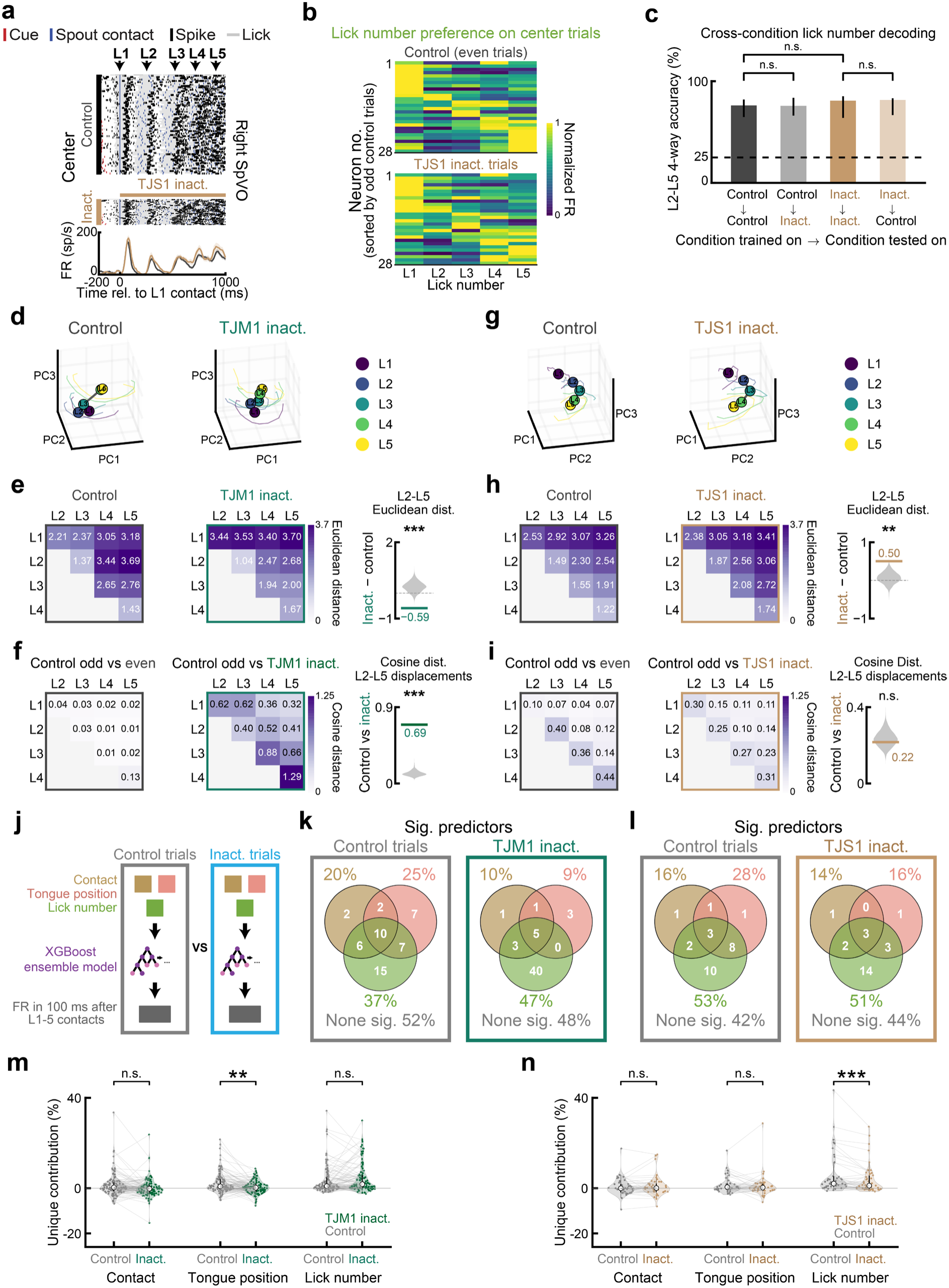
TJM1, but not TJS1, inactivation reorganizes lick number encoding in the trigeminal nucleus (TN). **a–c,** Same as Fig. 4f–h but for the TJS1-inactivated dataset. **d,** First three principal components (PCs) of population activity from −60 ms to +60 ms relative to contact on each lick number in center trials (first lick L1, second lick L2, etc.). Left, control trials; right, TJM1-inactivated trials (TJM1 inact.). **e,** Matrices representing pairwise L1–L5 Euclidean distance in control (left) and TJM1-inactivated trials (center). Right, observed difference (inact. − control) in mean pairwise L2–L5 Euclidean distance against the permuted null. **f,** Left, matrix representing cosine distance between pairwise L1–L5 displacements in odd control trials and the same displacements in even control trials. Center, same as left but comparing displacements in control trials and those in inactivated trials. Right, the observed mean cosine distance between pairwise L2–L5 displacements in control and those in inactivated trials (same statistics as center) against the permuted null. L2–L5 was chosen because L1 was only partially inactivated (Fig. 3a, Methods). **d–f** computed in the space of the top 15 PCs (>90% of variance). PCA was fitted jointly on control and inactivated trials. n = 82 units (Methods), 11 sessions. **e, f,** P < 0.001. **g–i,** Same as **d–f** but for the TJS1-inactivated dataset; top 18 PCs. n = 75 units, 11 sessions. **h,** P = 0.0040; **i,** P = 0.6414. **j,** XGBoost ensemble model predicting firing rate in the 100 ms after contact of each lick, same as Fig. 2h but control and inactivated trials were modeled separately. **k,** Number of neurons with each predictor family as a significant predictor (sig. predictor) based on full model performance over partial models (one-sided permutation tests) in control trials (left) and TJM1-inactivated trials (right). **l,** Same as **k** but with the TJS1-inactivated dataset. **m,** Unique contribution by contact (left), tongue position (center), and lick number (right) in control (gray) versus TJM1-inactivated trials. Unique contribution is defined as full model performance over the partial model without the predictor. n = 102 neurons. **n,** Same as **m** but with the TJS1-inactivated dataset (TJS1-inactivated trials in tan). n = 43 neurons. For **e**, **f**, **h**, **i**, two-sided permutation tests. For **m**, **n**, two-sided Wilcoxon signed-rank test, Bonferroni corrected. **P < 0.01; ***P < 0.001; n.s., not significant. Exact statistics (**c**, **m**, **n**) in Supplementary Tables 7 and 8.

