## Supplementary Tables 1-8 for "Motor cortex shapes sensorimotor and cognitive signals in a primary somatosensory nucleus"

**Supplementary Table 1. Kinematics of licks with bilateral TN perturbation.** Two-sided hierarchical bootstrap tests were performed to test kinematics differences between control (off) and TN-perturbed (on) trials. IQR from 1,000 hierarchical bootstraps. Raw two-sided P-values in the tables were compared against a Bonferroni corrected threshold ($p < 0.05/5 = 0.01$ for L3 protrusion (prot.) angle, $p < 0.05$ for L3 protrusion probability, and $p < 0.05/3 = 0.0167$ for all other variables). n = 5 animals for L3 protrusion probability (Methods) and n = 6 animals for all other variables.

| TN perturbation | Left | | Off vs On | Center | | Off vs On | Right | | Off vs On | Figure panel |
| --- | --- | --- | --- | --- | --- | --- | --- | --- | --- | --- |
| Off vs On | Median | IQR [25% 75%] | *P*-value | Median | IQR [25% 75%] | *P*-value | Median | IQR [25% 75%] | *P*-value | |
| L3 protrusion angle (deg) | | | | | | | | | | |
| Off | -7.19 | [-7.41 -5.00] | <0.0010 | -0.85 | [-1.65 0.21] | 0.3620 | 9.05 | [7.68 9.96] | 0.0160 | Fig 1d |
| On | 2.73 | [-0.97 5.95] | | 2.82 | [-0.77 6.11] | | 1.79 | [-0.65 2.88] | | |
| *p* left vs right laser off | <0.0010 | | | | | | | | | |
| *p* left vs right laser on | 0.712 | | | | | | | | | |
| L4 protrusion angle (deg) | | | | | | | | | | |
| Off | -10.27 | [-11.31 -9.04] | | -1.39 | [-2.30 -0.40] | | 9.23 | [7.83 10.47] | | |
| *p* left vs right | <0.0010 | | | | | | | | | |
| L5 protrusion angle (deg) | | | | | | | | | | |
| Off | -10.45 | [-11.24 -9.34] | | -2.50 | [-2.88 -0.38] | | 11.16 | [8.96 11.47] | | |
| *p* left vs right | <0.0010 | | | | | | | | | |
| L2-L3 interval (ms) | | | | | | | | | | |
| Off | 184.00 | [172.00 198.00] | 0.0100 | 174.75 | [173.00 182.00] | 0.0120 | 184.50 | [163.00 205.50] | 0.0300 | Fig 1e |
| On | 245.00 | [224.00 271.88] | | 229.50 | [229.75 264.50] | | 226.00 | [226.50 263.50] | | |
| L3 protrusion probability | | | | | | | | | | |

| | | | | | | | | | | |
|---|---|---|---|---|---|---|---|---|---|---|
| Off | 1.00 | [0.99 1.00] | 0.0980 | | | | | | | ED Fig 1c |
| On | 0.70 | [0.40 0.73] | | | | | | | | |
| L3 contact probability | | | | | | | | | | |
| Off | 0.97 | [0.72 0.98] | <0.0010 | 0.93 | [0.80 0.98] | <0.0010 | 0.92 | [0.87 0.96] | <0.0010 | ED Fig 1d |
| On | 0.25 | [0.00 0.43] | | 0.13 | [0.00 0.23] | | 0.32 | [0.07 0.50] | | |
| L3 CSM probability | | | | | | | | | | |
| Off | 0.15 | [0.04 0.28] | 0.2360 | 0.08 | [0.04 0.20] | 0.1500 | 0.13 | [0.07 0.19] | 0.1640 | ED Fig 1e |
| On | 0.44 | [0.26 0.54] | | 0.64 | [0.37 0.74] | | 0.41 | [0.24 0.58] | | |
| L3 duration (ms) | | | | | | | | | | |
| Off | 88.25 | [82.50 108.00] | 0.0900 | 94.00 | [89.50 101.25] | 0.2260 | 97.75 | [88.00 99.00] | <0.0010 | ED Fig 1f |
| On | 67.50 | [66.25 79.00] | | 83.00 | [71.50 93.00] | | 74.00 | [68.00 83.00] | | |
| L3 pathlength (mm) | | | | | | | | | | |
| Off | 11.60 | [10.82 12.15] | 0.0240 | 10.95 | [10.87 11.27] | 0.0600 | 11.20 | [10.96 11.42] | <0.0010 | ED Fig 1g |
| On | 8.29 | [5.74 8.61] | | 8.39 | [6.49 9.02] | | 7.82 | [6.43 8.46] | | |
| L3 peak speed (mm/s) | | | | | | | | | | |
| Off | 268.12 | [260.21 272.57] | 0.1060 | 267.98 | [262.96 275.53] | 0.1860 | 274.30 | [267.27 279.50] | 0.2560 | ED Fig 1h |
| On | 212.21 | [173.27 231.48] | | 216.78 | [168.15 248.88] | | 211.33 | [170.39 244.75] | | |
| L3 # of acc. peaks | | | | | | | | | | |
| Off | 6.50 | [6.00 8.00] | 0.9380 | 7.00 | [7.00 7.50] | 0.7060 | 8.75 | [7.00 9.00] | 0.4540 | ED Fig 1i |
| On | 7.00 | [6.50 7.50] | | 8.50 | [7.00 8.50] | | 7.00 | [6.50 7.00] | | |

**Supplementary Table 2. Signal mixing in TN neurons compared against chance.** Each signal was independently permuted across neurons tested for it to obtain the count of neurons carrying pairs of signals by chance. Two-sided permutation tests. Raw two-sided P-values in the tables were compared against a Bonferroni corrected threshold ($p < 0.05/21 = 0.0024$). $n = 606$ neurons.

| Pairs of combinations | Observed | Expected (mean) | Null range [2.5% 97.5%] | *P*-value |
| --- | --- | --- | --- | --- |
| Contact × Lick phase | 63 | 52.0 | [45 58] | 0.0010 |
| Contact × Lick number | 51 | 30.3 | [23 38] | 0.0002 |
| Contact × Tongue position | 48 | 29.1 | [22 37] | 0.0002 |
| Contact × Persistent selectivity | 30 | 23.1 | [16 30] | 0.0756 |
| Contact × Previous trial type | 10 | 9.6 | [5 15] | 0.9979 |
| Contact × Cue | 5 | 8.9 | [4 14] | 0.1796 |
| Lick phase × Lick number | 203 | 182.0 | [172 192] | 0.0002 |
| Lick phase × Tongue position | 186 | 174.6 | [165 184] | 0.0256 |
| Lick phase × Persistent selectivity | 140 | 138.8 | [129 148] | 0.8749 |
| Lick phase × Previous trial type | 55 | 57.4 | [50 65] | 0.6281 |
| Lick phase × Cue | 55 | 53.4 | [46 61] | 0.7965 |
| Lick number × Tongue position | 132 | 102.0 | [91 113] | 0.0002 |
| Lick number × Persistent selectivity | 96 | 80.9 | [70 92] | 0.0068 |
| Lick number × Previous trial type | 32 | 33.6 | [26 42] | 0.7905 |
| Lick number × Cue | 36 | 31.1 | [23 39] | 0.2738 |
| Tongue position × Persistent selectivity | 119 | 77.5 | [67 88] | 0.0002 |
| Tongue position × Previous trial type | 41 | 32.1 | [24 40] | 0.0416 |
| Tongue position × Cue | 31 | 29.9 | [22 38] | 0.8659 |
| Persistent selectivity × Previous trial type | 35 | 25.5 | [18 33] | 0.0238 |
| Persistent selectivity × Cue | 31 | 23.7 | [16 31] | 0.0810 |
| Previous trial type × Cue | 10 | 10.8 | [6 17] | 0.9335 |

**Supplementary Table 3. Spatial distribution of TN neurons with different properties.** Area under the receiver operating characteristic curve (AUC) indicates the probability a neuron with a signal lies more anterior than one without. Two-sided permutation tests. Raw two-sided P-values in the tables were compared against a Bonferroni corrected threshold. Significant L2 selectivity, $n = 551$ neurons, $p < 0.05/1 = 0.05$; L2 side selectivity, $n = 150$, $p < 0.05/3 = 0.0167$; L2 divergence latency, $n = 100$, $p < 0.05/5 = 0.01$; Sensorimotor and cognitive signals, $n = 606$, $p < 0.05/7 = 0.007$.

| | AUC | Confidence interval [2.5% 97.5%] | *P*-value | Figure panel |
| --- | --- | --- | --- | --- |
| Significant L2 selectivity | 0.60 | [0.55 0.66] | 0.0001 | ED Fig 3a |
| L2 side selectivity | | | | |
| Ipsilateral & Ipsilateral + center | 0.45 | [0.36 0.55] | 0.3325 | ED Fig 3b |
| Contralateral & contralateral + center | 0.57 | [0.48 0.67] | 0.1198 | |
| Pure center | 0.45 | [0.33 0.57] | 0.4385 | |
| L2 divergence latency | | | | |
| 0-20 ms | 0.50 | [0.28 0.73] | 0.9738 | ED Fig 3c |
| 20-40 ms | 0.57 | [0.41 0.72] | 0.3628 | |
| 40-60 ms | 0.56 | [0.45 0.68] | 0.3091 | |
| 60-80 ms | 0.42 | [0.29 0.55] | 0.2350 | |
| 80-100 ms | 0.41 | [0.23 0.60] | 0.3235 | |
| Sensorimotor and cognitive signals | | | | |
| Lick Phase | 0.55 | [0.49, 0.60] | 0.0649 | ED Fig 3k |
| Lick number | 0.60 | [0.55, 0.64] | 0.00015 | |
| Tongue position | 0.48 | [0.43, 0.53] | 0.4028 | |
| Persistent selectivity | 0.46 | [0.41, 0.51] | 0.1359 | |
| Previous trial type | 0.41 | [0.35, 0.48] | 0.0101 | |
| Cue | 0.59 | [0.52, 0.65] | 0.0113 | |
| Contact | 0.57 | [0.50, 0.64] | 0.0597 | |

**Supplementary Table 4. L3-L5 contact angles and protrusion angles in recentering trials.** Two-sided hierarchical bootstrap tests were performed to test differences between recentering (L>C and R>C) and center trials. Raw two-sided P-values in the tables were compared against a Bonferroni corrected threshold ($p < 0.05/2 = 0.025$). n = 47 sessions from 5 mice.

| | Left-Recenter (L>RC) | | Right-Recenter (R>RC) | | L>RC vs Center | R>RC vs Center | Figure panel |
| --- | --- | --- | --- | --- | --- | --- | --- |
| | Median | IQR [25% 75%] | Median | IQR [25% 75%] | $p$-value | $p$-value | |
| Contact angle (°) | | | | | | | |
| L3 | -7.01 | [-7.30 -6.17] | 5.55 | [5.36 6.24] | < 0.0010 | < 0.0010 | ED Fig 7b |
| L4 | 6.17 | [6.16 6.63] | -6.54 | [-7.88 -5.97] | < 0.0010 | < 0.0010 | |
| L5 | 3.92 | [2.91 4.25] | -5.12 | [-5.48 -4.71] | < 0.0010 | < 0.0010 | |
| Protrusion angle (°) | | | | | | | |
| L3 | -6.12 | [-6.22 -4.65] | 10.70 | [9.86 11.64] | < 0.0010 | < 0.0010 | ED Fig 7c |
| L4 | -8.06 | [-8.26 -7.39] | 8.82 | [8.37 10.69] | < 0.0010 | < 0.0010 | |
| L5 | -3.46 | [-3.69 -2.13] | 5.09 | [4.83 5.93] | < 0.0010 | < 0.0010 | |

**Supplementary Table 5. L3-L5 contact angles and protrusion angles in non-recentering trials.** Two-sided hierarchical bootstrap tests were performed to test differences between NON-recentering (left and right) and recentering (L>C and R>C) trials. IQR from 1,000 hierarchical bootstraps. Raw two-sided P-values in the tables were compared against a Bonferroni corrected threshold ($p < 0.05/2 = 0.025$). n = 47 sessions from 5 mice.

| | Left | | Center | | Right | | Left vs L>RC | Right vs R>RC | Figure panel |
|---|---|---|---|---|---|---|---|---|---|
| | Median | IQR [25% 75%] | Median | IQR [25% 75%] | Median | IQR [25% 75%] | *p*-value | *p*-value | |
| Contact angle (°) | | | | | | | | | |
| L3 | -7.05 | [-7.40 -6.25] | 0.47 | [-0.24 0.54] | 6.22 | [5.45 6.71] | 0.7960 | 0.6100 | ED Fig 7b |
| L4 | -3.62 | [-4.39 -3.64] | 0.61 | [0.13 0.72] | 5.31 | [4.86 5.54] | < 0.0010 | < 0.0010 | |
| L5 | -3.64 | [-3.87 -2.98] | -0.58 | [-1.00 0.03] | 4.65 | [4.40 5.34] | < 0.0010 | < 0.0010 | |
| Protrusion angle (°) | | | | | | | | | |
| L3 | -4.52 | [-5.65 -4.05] | 0.41 | [0.20 0.78] | 10.41 | [9.93 11.47] | 0.1740 | 0.9560 | ED Fig 7c |
| L4 | -8.80 | [-8.87 -8.36] | -0.72 | [-0.75 -0.03] | 10.71 | [10.38 12.42] | 0.0900 | < 0.0010 | |
| L5 | -10.60 | [-11.06 -10.17] | 0.45 | [-0.07 1.47] | 12.60 | [11.86 13.09] | < 0.0010 | < 0.0010 | |

**Supplementary Table 6. L3-L4 protrusion angles with cortical photoinactivation.** Two-sided hierarchical bootstrap tests were performed to test differences between non-inactivated (off) and inactivated (on) conditions, and also between left and right inactivated trials. IQR from 1,000 hierarchical bootstraps. Raw two-sided P-values in the tables were compared against a Bonferroni corrected threshold ($p < 0.05/4 = 0.0125$). n = 18 for sessions with TJM1 inactivation and 11 for sessions with TJS1 inactivation.

| | Inact. | Left | | Off vs On | Center | | Off vs On | Right | | Off vs On | Figure panel |
|---|---|---|---|---|---|---|---|---|---|---|---|
| | Off vs On | Median | IQR [25% 75%] | *p*-value | Median | IQR [25% 75%] | *p*-value | Median | IQR [25% 75%] | *p*-value | |
| L3 protrusion angle (deg) | | | | | | | | | | | |
| TJM1 | Off | -11.52 | [-12.96 -10.15] | < 0.0010 | -2.38 | [-3.00 -1.84] | 0.0660 | 7.46 | [7.04 8.15] | 0.9460 | ED Fig 8b |
| | On | -1.06 | [-3.00 -0.42] | | 0.05 | [-0.84 1.48] | | 7.77 | [6.25 8.41] | | |
| *p* left vs right inact. on | | < 0.0010 | | | | | | | | | |
| TJS1 | Off | -8.45 | [-9.10 -7.87] | 0.3220 | -1.31 | [-1.87 -0.77] | 0.9940 | 8.15 | [7.91 8.61] | 0.7260 | ED Fig 8d |
| | On | -7.53 | [-8.48 -6.91] | | -1.64 | [-1.71 -0.68] | | 7.68 | [7.65 8.36] | | |
| *p* left vs center inact. on | | < 0.0010 | | | | | | | | | |
| L4 protrusion angle (deg) | | | | | | | | | | | |
| TJM1 | Off | -10.85 | [-12.32 -10.59] | < 0.0010 | -1.06 | [-1.46 0.10] | 0.2840 | 11.98 | [11.09 12.54] | 0.0060 | ED Fig 8c |
| | On | -5.31 | [-6.24 -4.42] | | 0.92 | [-0.07 1.59] | | 8.28 | [7.31 8.95] | | |
| *p* left vs right inact. on | | < 0.0010 | | | | | | | | | |
| TJS1 | Off | -10.47 | [-10.66 -8.27] | 0.7460 | 0.42 | [0.24 0.94] | 0.7040 | 12.98 | [12.19 13.38] | 0.3460 | ED Fig 8e |
| | On | -10.88 | [-11.22 -9.00] | | 0.66 | [0.27 1.53] | | 12.19 | [11.74 12.65] | | |
| *p* left vs right inact. on | | < 0.0010 | | | | | | | | | |

**Supplementary Table 7. Lick number (L2-L5) decoding accuracy.** Population activity decoding with multinomial logistic regression. Two-sided permutation tests were performed to test 1) difference between training and testing within the same condition versus across the two conditions (transfer loss) and 2) difference between decoding accuracy within the control condition and within the inactivated condition. Raw two-sided P-values in the tables were compared against a Bonferroni corrected threshold ($p < 0.05/3 = 0.0167$).

| Inactivation target | Condition trained → condition tested on | Mean | 95% CI | Transfer-loss *P*-value | Control → Control vs Inact. → Inact. | Figure panel |
|---|---|---|---|---|---|---|
| TJM1 | Control → Control | 0.77 | [0.66 0.83] | 0.0099 | 0.4455 | Fig 4h |
| | Control → Inact. | 0.34 | [0.22 0.45] | | | |
| | Inact. → Inact. | 0.83 | [0.65 0.89] | 0.0099 | | |
| | Inact. → Control | 0.40 | [0.25 0.47] | | | |
| TJS1 | Control → Control | 0.70 | [0.60 0.78] | 0.6634 | 0.4950 | ED Fig 10c |
| | Control → Inact. | 0.68 | [0.60 0.76] | | | |
| | Inact. → Inact. | 0.75 | [0.62 0.80] | 0.7426 | | |
| | Inact. → Control | 0.73 | [0.60 0.77] | | | |

**Supplementary Table 8. Unique predictor contribution in XGBoost models with cortical photoinactivation.** For each predictor family, two-sided Wilcoxon signed-rank tests were performed to test the differences between control and inactivated trials (TJM1, n = 102 neurons; TJS1, n = 43 neurons). Raw two-sided P-values in the tables were compared against a Bonferroni corrected threshold ($p < 0.05/3 = 0.0167$).

| Inactivation | Unique contribution of contact | | Ctrl. vs inact. | Unique contribution of tongue position | | Ctrl. vs inact. | Unique contribution of lick number | | Ctrl. vs inact. | Figure panel |
| --- | --- | --- | --- | --- | --- | --- | --- | --- | --- | --- |
| Control vs inactivated | Median | IQR [25% 75%] | *P*-value | Median | IQR [25% 75%] | *P*-value | Median | IQR [25% 75%] | *P*-value | |
| TJM1 inactivation | | | | | | | | | | |
| Control | 0.33 | [−1.28 2.49] | 0.0293 | 0.80 | [−0.37 4.02] | 0.0055 | 0.97 | [0.00 4.69] | 0.3220 | ED Fig 10m |
| Inactivated | −0.19 | [−1.93 1.46] | | 0.25 | [−1.43 1.95] | | 3.94 | [−0.01 12.91] | | |
| TJS1 inactivation | | | | | | | | | | |
| Control | −0.02 | [−1.78 1.88] | 0.7172 | 0.49 | [−0.63 2.05] | 0.3221 | 2.03 | [0.79 5.29] | 0.0006 | ED Fig 10n |
| Inactivated | 0.08 | [−1.53 2.05] | | 1.46 | [0.18 2.87] | | 2.22 | [0.25 5.02] | | |
